# GRACE: Spatial Domain Identification in Serial Sections via Spatial Expression Gradient Graph and Continual Learning

**DOI:** 10.64898/2026.12.28.777211

**Authors:** Meiyi Zhang, Haisheng Wu, Yuchen Pan, Qinghong Du, Jun Dai, Kang Xu, Yi Lin, Wei Shao, Qinghua Jiang, Wenyi Yang, Yusong Liu

**Author notes:** Corresponding authors: **Yusong Liu**, School of Interdisciplinary Medicine and Engineering, Harbin Medical University, **Wenyi Yang**, School of Life Science and Technology, Harbin Institute of Technology. These authors contributed equally to this work (Meiyi Zhang, Haisheng Wu, Yuchen Pan).

## Abstract

Spatial transcriptomics (ST) enables profiling of gene expression with spatial information. Accurate identification of spatial domains with similar expression patterns or biological functions is crucial in ST analysis, which requires capturing the spatial continuity of tissue microenvironments. This study proposes GRACE, a novel spatial domain identification framework for serial sections via spatial expression GRAdient graph and Continual lEarning. GRACE integrates a three-dimensional (3D) spatial expression gradient graph to capture continuous biological variations within individual slices, while employing a sequential continual learning paradigm to enforce microenvironmental consistency across adjacent slices. This dual mechanism effectively bridges intra-slice heterogeneity and inter-slice spatial continuity. Extensive benchmarks demonstrate that GRACE achieves superior performance compared to state-of-the-art methods and exhibits strong robustness across diverse ST platforms. Biologically, GRACE identifies invasive stromal niches in breast cancer and reconstructs intercellular communication networks in colorectal cancer, revealing insights missed by previous research. By precisely modeling the spatial continuity of microenvironments, GRACE facilitates new discoveries in elucidating biological mechanisms from 3D tissue contexts.

## Introduction

Spatial transcriptomics (ST) technologies have greatly expanded the ability to study tissue organization by preserving spatial context in gene expression measurements (*1, 2*). Understanding cellular interactions and extracellular matrices (ECM) in tumor or tissue microenvironments is critical for deciphering disease mechanisms and therapeutic responses. The accurate identification of spatial domains, defined as regions exhibiting spatially coherent gene expression and histological patterns, constitutes a foundational prerequisite for unraveling complex biological microenvironments. However, relying solely on discrete domain definitions overlooks a key biological reality: these environments are characterized by seamless transitions in cellular states driven by local signaling gradients within each section, as well as gradual anatomical shifts across consecutive sections (*3, 4*). Therefore, robust spatial domain identification needs to explicitly account for this intrinsic continuity.

Spatial domain identification strategies can be broadly categorized into single-slice and multi-slice methods. Early single-slice approaches primarily relied on non-spatial clustering algorithms (such as K-means (*5*), Louvain and Leiden (*6*)), which focused exclusively on transcriptomic similarity and treated spatial spots as isolated units while ignoring spatial coordinates. Contemporary methods address this limitation by integrating spatial coordinates with gene expression through spatial graph topology (*7-14*) or statistical priors (*15-17*). Although graph neural networks aggregate neighborhood information via message passing, most existing frameworks construct spatial graphs from isotropic 2D Euclidean proximity, failing to explicitly encode the directional anisotropy of continuous gene expression transitions. Furthermore, recent attempts like GASTON have introduced an isodepth scalar to fit these gene expression gradients and derive topographic maps (*3*). However, exclusively relying on this gradient may weaken the horizontal topological constraints of cells within the 2D physical space. In addition, single-slice approaches struggle to capture the complete spatial architecture of tissues due to their limited field of view. This limitation has driven the development of multi-slice methods, which aim to reconstruct global tissue organization by integrating information across consecutive sections.

Extending spatial domain identification to serial tissue sections primarily relies on spatial alignment and multi-slice integration. Alignment-dependent workflows first register adjacent slices into a shared coordinate system (e.g., via PASTE (*18*) or STalign (*19*)) to guide downstream joint modeling, leaving domain identification vulnerable to coordinate misalignment under tissue deformation or non-overlapping geometries. Conversely, alignment-free integration frameworks, spanning deep learning (e.g., SPIRAL (*20*), STAIG (*21*), spCLUE (*22*), STGAT (*23*)), statistical (e.g., PRECAST (*24*), BANKSY (*25*), MENDER (*26*)), and hybrid methods (e.g., STAligner (*27*), CellCharter (*28*)), directly learn batch-corrected, spatially aware embeddings in a joint space. However, these approaches still face a trade-off between batch-effect removal and biological signal conservation, potentially diminishing biological diversity due to over-correction (*29*). In addition, current pipelines often pool consecutive sections as unordered batches or assume static cross-slice domain correspondence, thereby failing to explicitly model inter-slice vertical continuity and progressive structural shifts across tissue depths.

Continual learning (CL) offers a principled paradigm for modeling ordered, progressively evolving data streams (*30*). CL was originally developed to mitigate catastrophic forgetting (knowledge overwriting during sequential training) (*31*) and has achieved broad success across sequential computer vision, video object tracking and detection, autonomous robotics, and longitudinal biomedical imaging (*32*). Inspired by complementary learning systems that balance rapid local adaptation with stable global knowledge consolidation (*33*), modern CL frameworks preserve structural continuity across consecutive observations without requiring simultaneous joint training on all historical data. In spatial transcriptomics, serial tissue sections naturally constitute an ordered sequence along the vertical tissue axis, exhibiting gradual anatomical shifts analogous to consecutive video frames or longitudinal scans. However, CL remains largely unexplored for serial-section spatial domain identification, as naive sequential fine-tuning risks erasing early-slice representations while overly rigid parameter constraints impede adaptation to emerging microenvironmental structures.

Here, we propose GRACE, a framework that leverages spatial expression gradient graphs and continual learning to model both intra-slice heterogeneity and inter-slice continuity. Specifically, GRACE constructs a topology-aware neighbor graph by integrating spatial coordinates with gene expression gradients, enabling Graph Attention Networks (GATs) to exploit expression anisotropy and distinguish directional structural constraints. For inter-slice continuity, we employ a sequential continual learning paradigm with a decoupled memory mechanism, ensuring coherent domain identification across consecutive sections without catastrophic forgetting. Extensive benchmarks show that GRACE achieves superior performance and robustness across diverse ST platforms. Beyond technical metrics, GRACE provides critical biological insights: it successfully distinguishes a stromal remodeling cancer-associated fibroblast (CAF) niche from a metabolically resistant subpopulation in human breast cancer and deciphers the directional ECM-receptor communication network at the invasive margin in Visium HD colorectal cancer data. By precisely modeling spatial continuity, GRACE facilitates a deeper understanding of complex biological mechanisms within 3D tissue contexts.

## Results

### Overview of GRACE

We developed GRACE, an integrative deep learning framework that captures the intrinsic dual continuity of tissue microenvironments to identify spatial domains across single and serial tissue sections (Fig. 1). GRACE combines discrete spatial topologies with continuous transcriptional gradients for intra-slice modeling, while employing a sequential continual learning strategy to preserve structural consistency across consecutive slices.

**Fig. 1.**
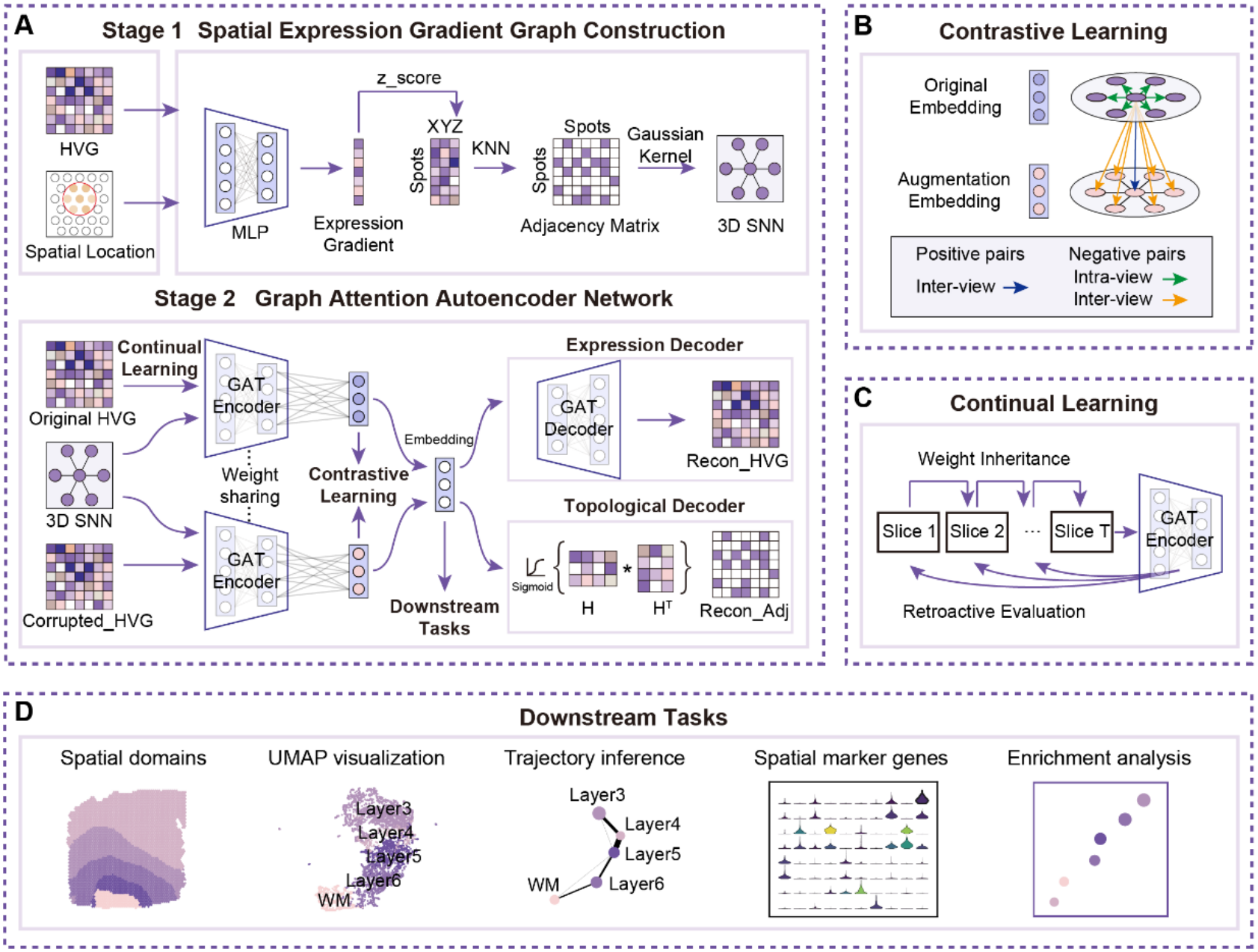
Overview of GRACE. **(A)** GRACE modeling pipeline comprising two stages. In Stage 1, expression gradient scalars inferred from the HVG expression matrix and spatial coordinates are combined with the 2D spatial coordinates to construct a 3D Spatial Neighbor Network (3D SNN). In Stage 2, a Graph Attention Autoencoder Network (GAT-AE) trained with continual learning and contrastive learning strategies extracts spot embeddings for downstream tasks. **(B)** Contrastive learning strategy. Latent representations are aligned by pulling inter-view positive pairs together while pushing intra-view and inter-view negative pairs apart. **(C)** Continual learning strategy. Consecutive tissue slices are processed sequentially, with weight inheritance used to update the GAT encoder, followed by retroactive evaluation across historical slices. **(D)** Downstream tasks, including spatial domain identification, UMAP visualization, trajectory inference, spatial marker gene identification, and pathway enrichment analysis.

For intra-slice modeling, GRACE operates through a two-stage training pipeline (Fig. 1A). Using the highly variable gene (HVG) expression matrix and 2D spatial coordinates as input, the first stage performs spatial expression gradient graph construction: a Spatial Expression Gradient Network infers per-spot continuous expression gradient scalars following a strategy akin to GASTON, and the z-score standardized gradient is fused with the original 2D coordinates to build a 3D Spatial Neighbor Network (3D SNN) via K-Nearest Neighbors (KNN) and adaptive Gaussian kernel fusion. This topology-aware graph simultaneously enforces 2D physical proximity and 1D transcriptional continuity, allowing downstream layers to exploit expression anisotropy.

The second stage employs a Graph Attention Autoencoder (GAT-AE) to learn discriminative low-dimensional representations from the 3D SNN (Fig. 1A). Specifically, feature perturbation generates a corrupted expression view to enhance representation robustness, and a weight-sharing GAT encoder aggregates local neighborhood information across both original and augmented views over the 3D SNN to produce dual-view latent embeddings. Concurrently, a self-supervised contrastive learning module aligns these representations by pulling together inter-view positive pairs while separating intra-view and inter-view negative pairs (Fig. 1B). The aggregated latent embedding is then routed to downstream tasks and passed through a dual-head decoder to reconstruct both the gene expression profile and the topological adjacency matrix.

For serial sections, GRACE processes consecutive slices in sequence through a continual learning (CL) paradigm (Fig. 1C). Specifically, GRACE first aligns expression matrices across slices to a universal feature space anchored by the terminal reference slice exhibiting the highest unsupervised Silhouette Coefficient (SC). It then employs a decoupled memory architecture: the local Spatial Expression Gradient Network is re-initialized for each slice to capture slice-specific spatial gradients, while the global GAT-AE parameters are sequentially inherited from the preceding slice and updated with halved learning rates and training epochs to mitigate catastrophic forgetting, complemented by retroactive evaluation across historical slices. Finally, the learned latent embeddings support diverse downstream tasks, including spatial domain identification, UMAP visualization, trajectory inference, spatial marker gene identification, and pathway enrichment analysis (Fig. 1D).

### GRACE Achieves Accurate Spatial Domain Identification, Sequential Modeling, and Robustness on the DLPFC Dataset

We first benchmarked GRACE against six state-of-the-art methods on the 12-slice human dorsolateral prefrontal cortex (DLPFC) dataset (*34*) (Fig. 2). On slice 151672, GRACE achieved the highest accuracy (Adjusted Rand Index (ARI) = 0.7885), substantially outperforming state-of-the-art methods GraphST (0.6417) and stGRL (0.6374) (Fig. 2A, B). Its latent embeddings yielded well-separated UMAP clusters, and PAGA reconstructed the expected linear cortical trajectory from Layer 3 to white matter (WM) (Fig. 2C). Ten independent random initializations on slice 151672 further confirmed GRACE’s superior stability (Fig. 2D). Across all 12 slices in single-slice mode, GRACE achieved competitive overall accuracy (mean ARI = 0.5480, outperforming five of six baselines; Fig. S1; Table S1).

**Fig. 2.**
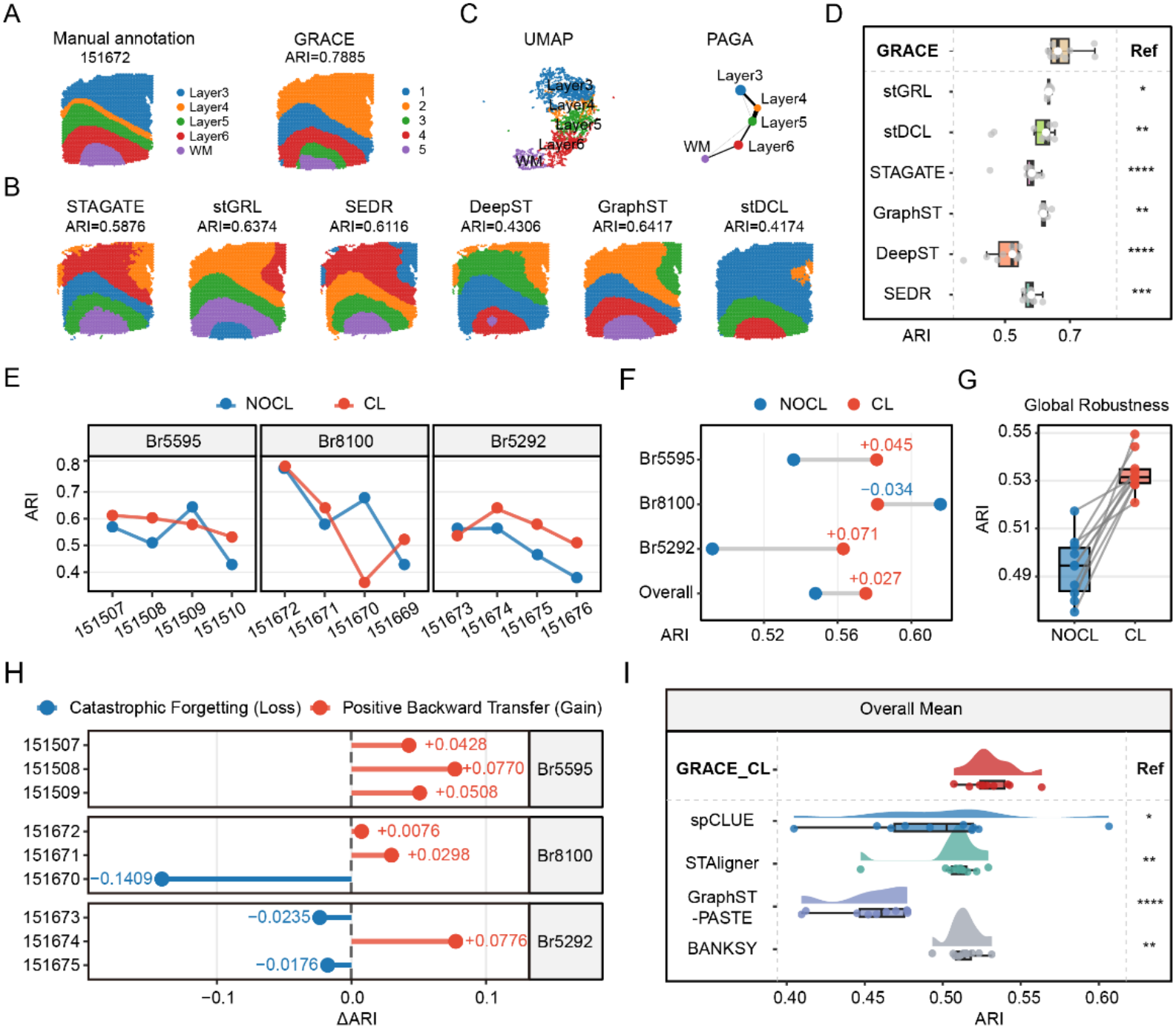
Spatial domain identification, sequential modeling, and multi-slice benchmarking performance on the DLPFC dataset. **(A)** Manual annotations of spatial domains for DLPFC slice 151672 (left) and spatial domain identification results by GRACE (right). **(B)** Spatial domain identification results for six single-slice benchmarking methods on slice 151672. **(C)** UMAP visualization of GRACE latent embeddings colored by manual annotations (left) and the corresponding PAGA trajectory graph (right). **(D)** Raincloud plots comparing the ARI distributions of GRACE and six single-slice baseline methods on slice 151672 across 10 independent random initializations (one-tailed Student’s *t*-test, B&H adjusted, *\**:*P <* 0.05, *\*\**:*P <* 0.01, *\*\*\**:*P <* 0.001, *\*\*\*\**:*P <* 0.0001). **(E)** Line plots comparing the ARI of independent NOCL training versus the CL strategy across sequential slices for three donors. **(F)** Net differences in average ARI between the NOCL baseline and CL approaches grouped by donor and the overall dataset. **(G)** Paired boxplot illustrating the global ARI distributions for NOCL versus CL across 10 independent random initializations. **(H)** Dumbbell plots illustrating the net change in ARI between Fresh and Retained evaluations for individual historical slices. Red indicates positive backward transfer, and blue indicates catastrophic forgetting. **(I)** Raincloud plots comparing the overall mean ARI of GRACE_CL against four multi-slice integration baselines across 10 independent random runs (one-tailed Student’s *t*-test, B&H adjusted, *\**:*P <* 0.05, *\*\**:*P <* 0.01, *\*\*\**:*P <* 0.001, *\*\*\*\**:*P <* 0.0001).

We next compared GRACE’s sequential continual learning paradigm (CL) against independent non-continual training (NOCL) to evaluate vertical continuity across consecutive sections, dynamically selecting the terminal anchor slice and traversal order based on the SC. In a single sequential run, CL improved the overall mean ARI across all 12 slices by +0.027 to 0.5753, surpassing all single-slice baselines, with gains in donors Br5595 (+0.045) and Br5292 (+0.071) (Fig. 2E, F; Fig. S2A, B). Across 10 independent random initializations, CL tightened ARI distributions and consistently elevated both global and donor-level median ARI across all three donors (Fig. 2G, Fig. S2C).

We compared each historical slice’s immediate “Fresh ARI” against its retroactive “Retained ARI” evaluated with final sequence weights to assess catastrophic forgetting (Fig. 2H, Fig. S2D). The results indicated that GRACE not only retained the structural memory of historical slices without severe accuracy degradation but frequently exhibited positive backward transfer. For example, across the Br5595 donor sequence (slices 151507 to 151509), the integration of subsequent slices resulted in consistent ARI gains for historical tissues (Fig. 2H). This confirms the decoupled memory mechanism intrinsically learns globally generalized spatial constraints rather than overfitting to a single sequence.

In addition to internal CL-versus-NOCL evaluations, we benchmarked GRACE_CL against four multi-slice integration baselines (spCLUE, STAligner, GraphST-PASTE, and BANKSY) across the three DLPFC donor sequences over 10 independent random runs. On the overall mean ARI summary, GRACE_CL achieved significant higher accuracy than all four multi-slice baselines (one-tailed Student’s *t*-test, Benjamini-Hochberg (B&H) adjusted *P* < 0.05) (Fig. 2I). Donor-stratified comparisons further demonstrated significant advantages on Br5595 and Br8100 (Fig. S2E), consistent with the qualitative spatial domain visualizations across all 12 slices (Fig. S3).

Finally, on DLPFC slice 151672, ablating the 1D Spatial Expression Gradient module, topological adjacency reconstruction, or contrastive learning each caused substantial declines in clustering accuracy, confirming that all three components act synergistically to sharpen laminar boundaries (Fig. S4). Grid search across all 12 DLPFC slices further demonstrated that GRACE maintains stable performance across a wide range of topological and contrastive loss weight combinations (Fig. S5). Moreover, computational profiling across all seven benchmark datasets revealed a favorable efficiency trade-off, combining fast runtimes and a minimal CPU memory footprint with bounded peak GPU memory suitable for standard single-GPU workstations (Fig. S6).

### GRACE Preserves Laminar Continuity and Biological Fidelity in Mouse Primary Visual Cortex

We analyzed the three-slice BaristaSeq mouse primary visual cortex (VISp) dataset spanning six cortical layers (VISp_I to VISp_wm) (*35*) (Fig. 3) to further evaluate GRACE on a cell-level imaging-based platform. GRACE accurately delineated the laminar architecture across all three sections, achieving a mean ARI of 0.6776 (Fig. 3A). Across 10 independent random runs, GRACE significantly outperformed three of four multi-slice baseline methods (one-tailed Student’s *t*-test, B&H adjusted *P* < 0.05; Fig. 3B), while achieving comparable to slightly higher overall ARI distributions relative to the strongest baseline, BANKSY. Qualitative visualizations across the three slices further confirmed that GRACE produced clean, anatomically coherent cortical bands with minimal intra-layer mixing compared with competing baselines (Fig. S7).

**Fig. 3.**
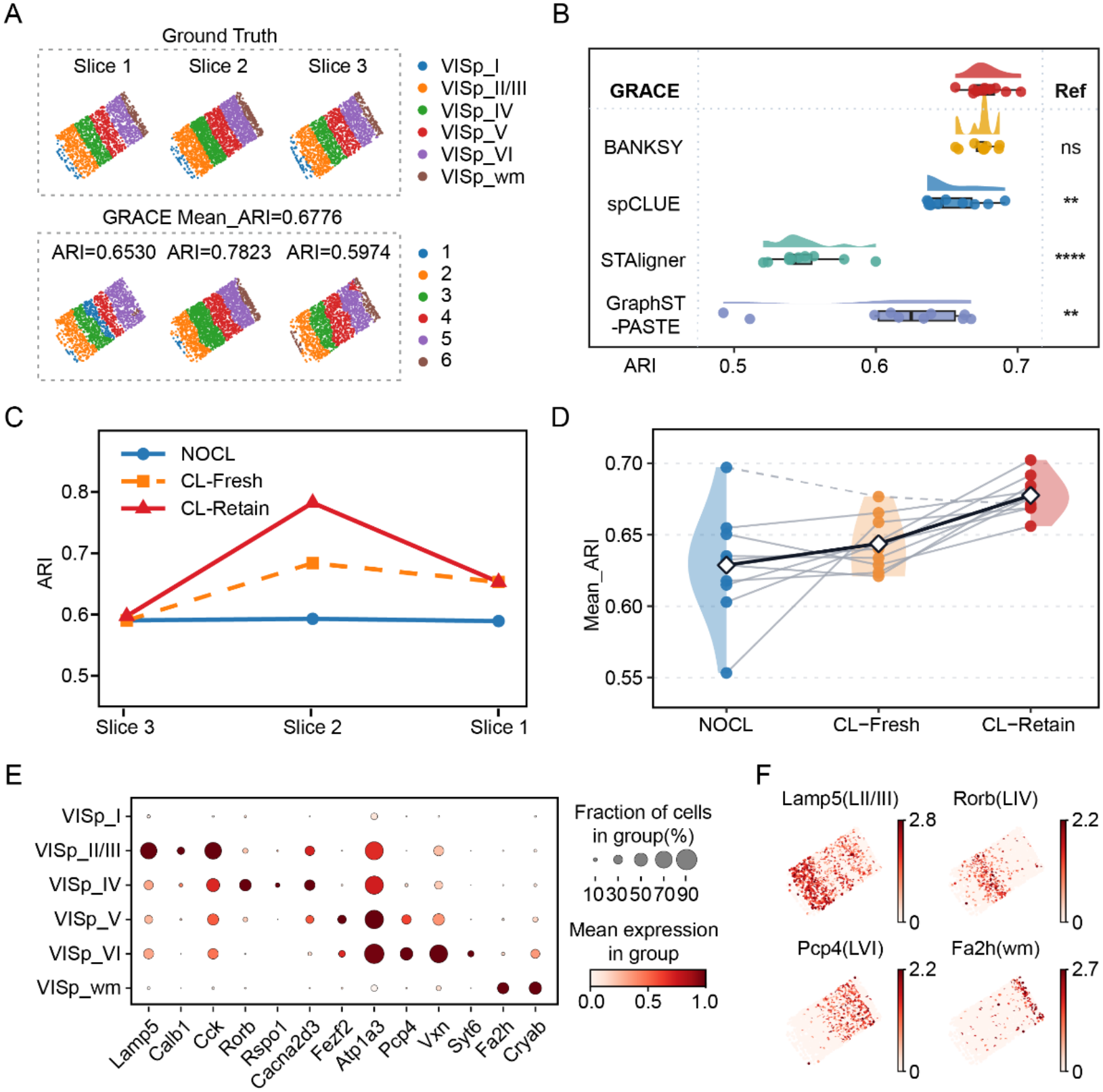
Spatial domain identification, continual learning performance, and marker gene validation on the Mouse Primary Visual Cortex dataset. **(A)** Ground-truth cortical layer annotations (top) and spatial domains identified by GRACE (bottom) across three consecutive slices. **(B)** Raincloud plots comparing the ARI distributions of GRACE against four multi-slice integration baselines across 10 independent random runs (one-tailed Student’s *t*-test, B&H adjusted, *\** : *P <* 0.05, *\*\** : *P <* 0.01, *\*\*\** : *P <* 0.001, *\*\*\*\** : *P <* 0.0001, ns:not significant). **(C)** Line plots tracking slice-wise ARI along the Slice 3 to Slice 1 sequence for independent NOCL training, immediate CL-Fresh training, and retroactive CL-Retain evaluation. **(D)** Paired raincloud and distribution plots summarizing the mean ARI across 10 independent random initializations for NOCL, CL-Fresh, and CL-Retain. **(E)** Dotplot displaying the fraction of expressing cells (dot size) and scaled mean expression (color intensity) of canonical layer-specific marker genes across the six cortical layers on Slice 2. **(F)** Spatial expression maps of four representative marker genes on Slice 2.

We next evaluated sequential memory dynamics along the Slice 3 to Slice 1 traversal order (Fig. 3C). Compared with independent non-continual training (NOCL), continual learning (CL-Fresh and CL-Retain) yielded consistent accuracy gains on Slice 2 and Slice 1, with retroactive evaluation (CL-Retain) substantially boosting Slice 2 performance without degrading historical slices. Across 10 independent random initializations, paired comparisons confirmed a steady upward progression in mean ARI from NOCL to CL-Fresh and CL-Retain (Fig. 3D).

Finally, to verify the biological fidelity of the identified domains, we examined canonical layer-specific marker genes on Slice 2. The dotplot confirmed distinct, anatomically ordered transcriptional signatures across the six cortical layers (Fig. 3E), and spatial expression maps of representative markers (*Lamp5, Rorb, Pcp4*, and *Fa2h*) further recapitulated the sharp, continuous laminar bands identified by GRACE (Fig. 3F).

Together, these results demonstrate that GRACE’s continual learning framework generalizes effectively from sequencing-based spot arrays to cell-level imaging-based serial sections, preserving both cross-slice structural continuity and genuine laminar biology without overfitting to specific platform characteristics.

### GRACE Generalizes Across Diverse Spatial Transcriptomics Platforms

We benchmarked GRACE against six baseline methods across four representative datasets spanning targeted image-based (osmFISH (*36*), MERFISH (*37*), and STARmap (*38*)) and genome-wide sequencing-based (Stereo-seq (*39*)) technologies, covering diverse spatial resolutions, cell counts, and gene panel sizes (Table S2). Across all four platforms, GRACE consistently ranked first in ARI, achieving an average relative ARI gain of 14.8% over the runner-up method on each dataset and significantly outperforming every competing baseline (one-tailed Student’s *t*-test, B&H adjusted *P* < 0.05) (Fig. 4).

**Fig. 4.**
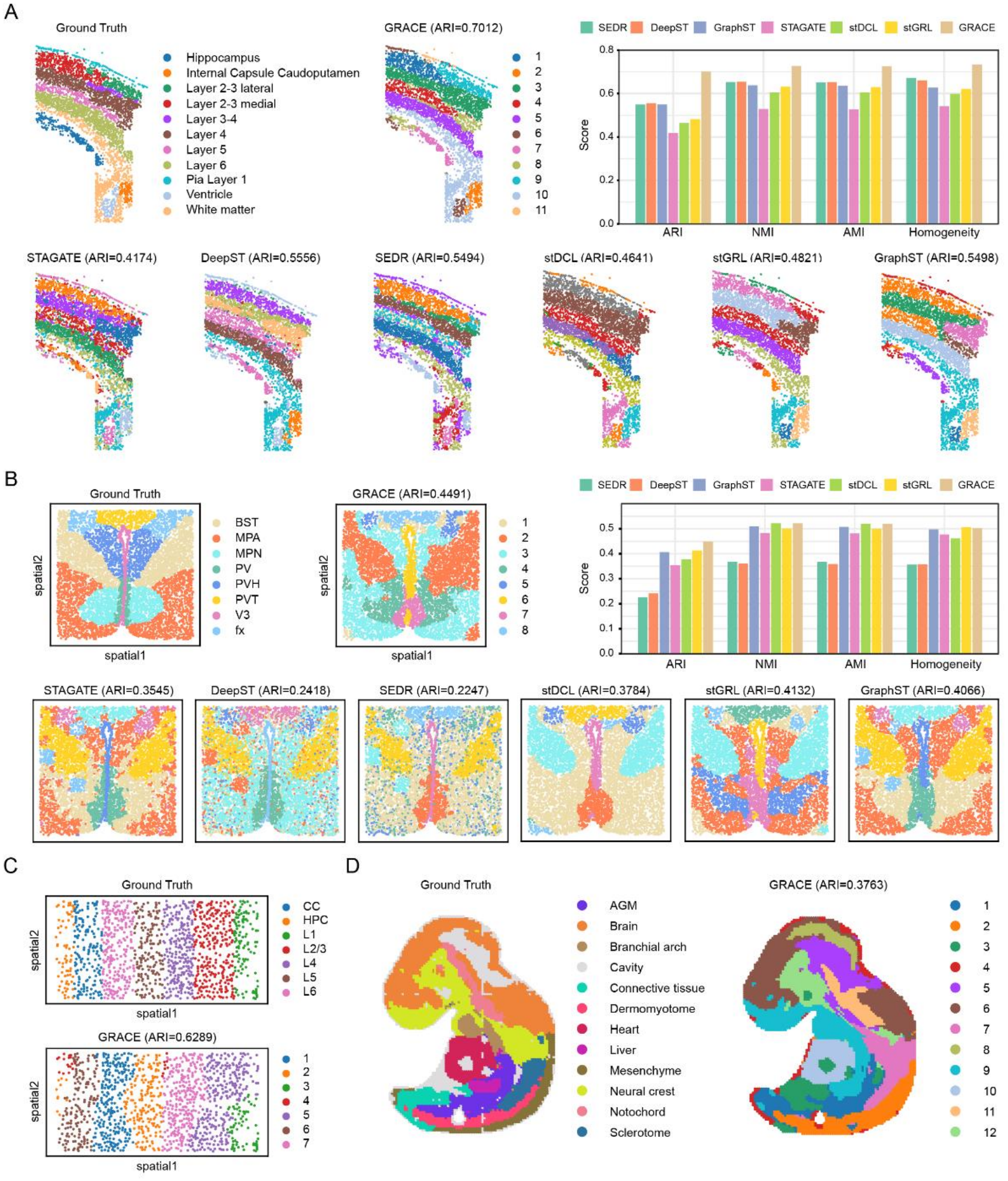
Performance of GRACE and baseline methods across diverse spatial transcriptomics platforms. **(A)** Evaluation on the osmFISH mouse somatosensory cortex dataset, showing manual annotations (top left), spatial domains identified by GRACE (top middle), quantitative comparison of clustering metrics (top right), and spatial clustering results of six baseline methods (bottom). **(B)** Evaluation on the MERFISH mouse hypothalamus dataset, showing manual annotations (top left), spatial domains identified by GRACE (top middle), quantitative comparison of clustering metrics (top right), and spatial clustering results of baseline methods (bottom). **(C)** Evaluation on the STARmap mouse primary visual cortex (V1) dataset, showing manual annotations and spatial domains identified by GRACE. **(D)** Evaluation on the Stereo-seq mouse embryo dataset, showing manual annotations and spatial domains identified by GRACE.

Beyond ARI rankings, visual and multi-metric comparisons revealed clear structural advantages in how GRACE resolves tissue architecture. On laminar cortical tissues (osmFISH and STARmap), GRACE delineated sharp, anatomically faithful cortical boundaries even with ultra-sparse gene panels (Fig. 4A, C; Fig. S8), effectively reducing domain mixing and intra-layer misclassification. On anatomically intricate or genome-wide tissues (MERFISH hypothalamus and Stereo-seq mouse embryo), GRACE maintained top-tier or highly competitive Normalized Mutual Information (NMI), Adjusted Mutual Information (AMI), and Homogeneity scores alongside leading ARI performance, demonstrating its ability to balance local transcriptional purity with coherent, continuous global tissue organization (Fig. 4B, D; Fig. S9).

Taken together, these results demonstrate that explicitly encoding continuous transcriptional gradients within a topology-aware graph prevents both boundary blurring and spatial over-fragmentation, confirming GRACE’s robustness and generalizability across diverse spatial transcriptomics platforms.

### GRACE Reveals Intratumoral Heterogeneity in Human Breast Cancer

We analyzed a human breast cancer dataset (*40*) comprising 20 annotated sub-regions to evaluate the capacity of GRACE to characterize highly complex tumor microenvironments (Fig. 5). These regions encompass invasive ductal carcinoma (IDC), ductal/lobular carcinoma in situ (DCIS/LCIS), healthy tissue, and the tumor edge (Fig. 5A). GRACE achieved the highest ARI (0.6389; Fig. 5B, D) and significantly outperformed all six baselines across 10 independent runs (one-tailed Student’s *t*-test, B&H adjusted *P* < 0.01; Fig. 5C).

**Fig. 5.**
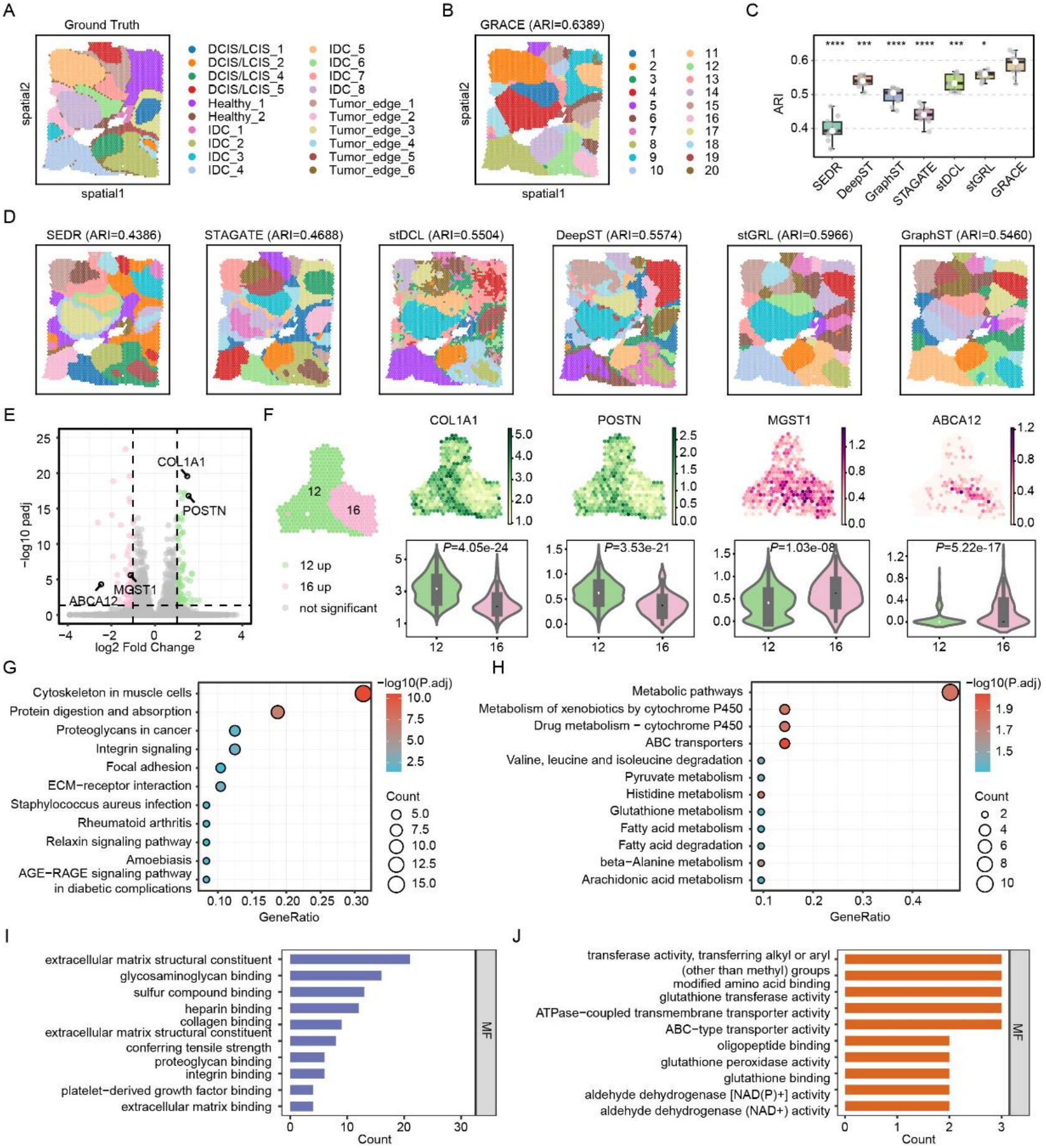
Characterization of spatial heterogeneity in the human breast cancer microenvironment. **(A)** Ground truth annotations comprising 20 sub-regions. **(B)** Spatial domains identified by GRACE. **(C)** Boxplots comparing the ARI scores of GRACE and six baseline methods across 10 independent evaluations (one-tailed Student’s *t*-test, B&H adjusted, *\** : *P <* 0.05, *\*\** : *P <* 0.01, *\*\*\** : *P <* 0.001, *\*\*\*\** : *P <* 0.0001). **(D)** Spatial domain identification results of the baseline methods. **(E)** Volcano plot highlighting DEGs between Domain 12 and Domain 16. **(F)** Spatial feature plots and violin plots depicting the expression levels of representative marker genes for Domain 12 and Domain 16. **(G-H)** KEGG pathway enrichment analysis for upregulated genes in Domain 12 (G) and Domain 16 (H). **(I-J)** Gene Ontology Molecular Function enrichment analysis for upregulated genes in Domain 12 (I) and Domain 16 (J).

Beyond mapping broad morphological boundaries, the topology-aware latent representations generated by GRACE elucidated significant intratumoral heterogeneity.

Notably, the region originally annotated uniformly as “IDC_2” was finely delineated into two spatially distinct subpopulations: Domain 12 and Domain 16 (Fig. 5B). Head-to-head differential expression analysis between Domain 12 and Domain 16 identified 122 differentially expressed genes (|log2FC| ≥ 1, B&H False Discovery Rate (FDR) < 0.05) (Fig. 5E).

Among these DEGs, we observed a striking divergence in marker gene expression. Domain 12 specifically upregulated stroma and matrix-remodeling-related genes, including collagen family members (e.g., *COL1A1*) and periostin (*POSTN*) (*41, 42*). In contrast, Domain 16 exhibited marked upregulation of key metabolic enzymes and transporters, such as *MGST1* (microsomal glutathione S-transferase 1) and *ABCA12* (ATP-binding cassette transporter) (Fig. 5F) (*43*). The distinct spatial expression patterns of these canonical genes confirm that these morphologically similar regions harbor fundamentally different molecular characteristics.

Gene Ontology (GO) and Kyoto Encyclopedia of Genes and Genomes (KEGG) enrichment analyses showed that Domain 12 was significantly enriched in pathways related to integrin signaling, focal adhesion, and extracellular matrix structural constituents (Fig. 5G, I). Given that *POSTN* and *COL1A1* are well-established markers of cancer-associated fibroblasts (CAFs) implicated in stromal stiffening (*41, 42*), together with elevated CAF and epithelial-mesenchymal transition (EMT) signature scores, reduced epithelial scores, and fibrous stromal morphology on the matched H&E image (Fig. S10), this functional profile indicates that Domain 12 likely represents an invasive, CAF-enriched matrix-remodeling stromal niche interfacing with tumor cells. Conversely, the enrichment analysis for Domain 16 corroborated its metabolic gene signature, primarily highlighting xenobiotic metabolism, glutathione transferase activity, and drug metabolism via cytochrome P450 (Fig. 5H, J) (*43*). The concurrent activation of these detoxification pathways and ATP-binding cassette transporters suggests that the cells within Domain 16 possess robust detoxification capabilities, high metabolic adaptability, and potential multidrug chemoresistance.

Together, these findings confirm that the sub-domains delineated by GRACE within histologically uniform tumor regions reflect genuine functional specialization rather than algorithmic over-clustering. By integrating continuous transcriptional gradients into a topology-aware graph, GRACE balances global structural fidelity with local sensitivity, resolving spatially cohesive microenvironmental niches without introducing arbitrary fragmentation.

### GRACE Deciphers Functional Heterogeneity at Near-Cellular Resolution in Colorectal Cancer

We analyzed a 16 µm-binned Visium HD human colorectal cancer (CRC) dataset (*44*) to evaluate GRACE at near-cellular resolution (Fig. 6). Following targeted spatial cropping to capture the critical interface encompassing normal colonic glands, the tumor invasive margin, and the surrounding stroma, stringent quality control retained 6,526 high-quality spatial bins and 14,408 genes. Utilizing the top 2,000 highly variable genes, GRACE effectively partitioned the complex tissue architecture into 10 distinct spatial domains.

**Fig. 6.**
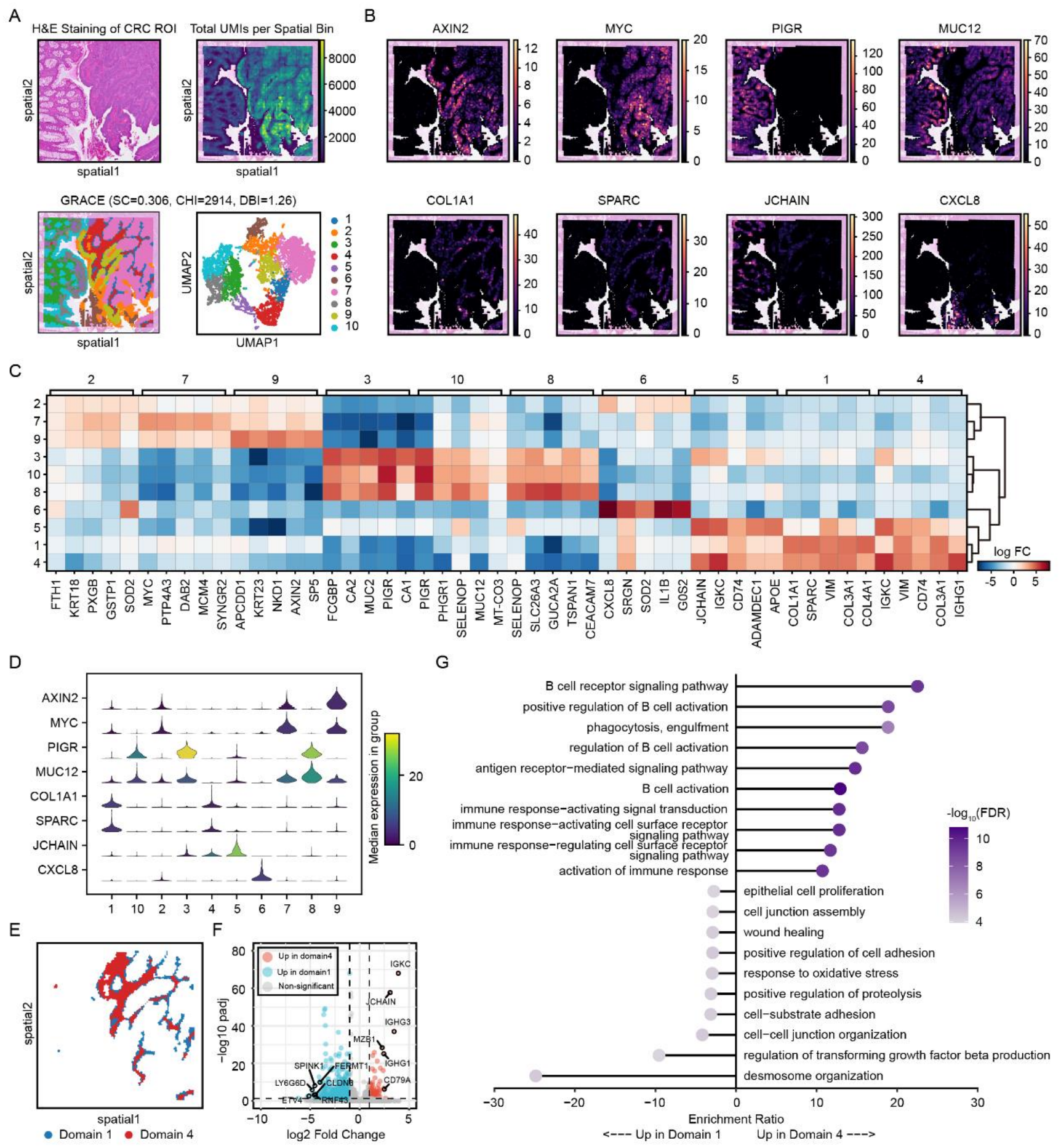
High-resolution spatial transcriptomic profiling of the colorectal cancer microenvironment. **(A)** Global spatial landscape of the selected region of interest (ROI), including H&E staining, spatial transcript density (total UMIs per bin), spatial domains identified by GRACE (k=10), and UMAP embedding of the 6,526 high-quality spatial bins. **(B)** Spatial expression maps of representative marker genes for the tumor epithelium (*AXIN2, MYC*), normal mucosa (*PIGR, MUC12*), stroma (*COL1A1, SPARC*), and immune infiltration (*JCHAIN, CXCL8*). **(C)** Heatmap illustrating the top differentially expressed genes across the 10 spatial domains. **(D)** Stacked violin plots demonstrating the expression distribution of the representative marker genes. **(E)** Spatial map highlighting Domain 1 (blue) and Domain 4 (red) at the tumor invasive margin. **(F)** Volcano plot of differentially expressed genes between Domain 1 and Domain 4. **(G)** Divergent lollipop plot of GO enrichment analysis comparing Domain 1 and Domain 4.

These transcriptomic domains exhibited high physical concordance with the underlying tissue morphology (Fig. 6A). Because ground truth annotations are unavailable for this dataset, we quantitatively evaluated the clustering performance using three internal evaluation metrics: the Silhouette Coefficient (SC), Calinski-Harabasz Index (CHI), and Davies-Bouldin Index (DBI). GRACE achieved the highest Silhouette Coefficient (SC = 0.306) and Calinski-Harabasz Index (CHI = 2,914) alongside a competitive Davies-Bouldin Index (DBI = 1.26), outperforming baselines in spatial cohesiveness and boundary clarity (Fig. S11).

We further evaluated the spatial distribution of established marker genes (Fig. 6B, D). Tumor epithelial regions were characterized by high expression of Wnt signaling and proliferation markers, such as *AXIN2* and *MYC*, while the adjacent differentiated mucosal epithelium highly expressed *PIGR* and *MUC12* (*45*). Furthermore, distinct stromal and microenvironmental compartments were specifically demarcated by *COL1A1, SPARC, JCHAIN*, and *CXCL8*. A global transcriptomic heatmap (Fig. 6C) and stacked violin plots (Fig. 6D) across all domains confirmed the robust molecular signatures defining each spatial niche.

Notably, the high-resolution clustering defined two transcriptionally distinct tumor microenvironment (TME) compartments physically juxtaposed at the tumor margin: Domain 1 and Domain 4 (Fig. 6E). Differential expression analysis revealed that Domain 4 significantly upregulated B-cell and plasma-cell markers, including *IGKC, JCHAIN, IGHG1*, and *CD79A* (Fig. 6F) (*46, 47*). Conversely, Domain 1 exhibited significant upregulation of genes associated with tumor invasion, epithelial aggressiveness, and boundary remodeling, such as *ETV4, LY6G6D, SPINK1*, and *FERMT1*, alongside elevated expression of stromal ECM markers (e.g., *COL1A1, SPARC*, and *VIM*; Fig. 6C).

GO enrichment analysis comparing Domain 4 and Domain 1 demonstrated a clear biological dichotomy (Fig. 6G). Domain 4 was predominantly enriched for immune-activating processes, including B cell receptor signaling and phagocytosis, identifying it as an active B-cell- and plasma-cell-enriched immune hub within the peritumoral stroma. In contrast, Domain 1 was enriched for epithelial cell proliferation, desmosome organization, wound healing, positive regulation of cell adhesion, and the regulation of transforming growth factor-beta (TGF-β) production, characterizing it as an invasive, desmoplastic tumor-stroma margin physically juxtaposed with the adjacent immune-infiltrated bed.

Collectively, these results highlight GRACE’s ability to resolve fine-grained microenvironmental architecture at near-cellular resolution. Whereas conventional spatial clustering methods often produce speckled, fragmented boundaries under high-resolution bin sparsity (Fig. S11), GRACE leverages local transcriptional continuity to cleanly segregate adjacent yet functionally distinct tumor-stroma and immune compartments along the tumor invasive margin.

### GRACE-Defined Spatial Domains Enable Directional Interactome Profiling at the Invasive Margin

We leveraged GRACE delineated spatial domains to reconstruct intercellular signaling dynamics through spatially resolved cell-cell communication (CCC) inference at the CRC invasive margin (Fig. 7). Bidirectional CCC profiling between Domain 1 and Domain 4 revealed distinct, receptor-specific communication programs (Fig. 7A). Whereas signaling from Domain 4 to Domain 1 engaged diverse integrin complexes, signals emitted from Domain 1 toward Domain 4 exhibited high interaction probabilities specifically converging on the *CD44* receptor.

**Fig. 7.**
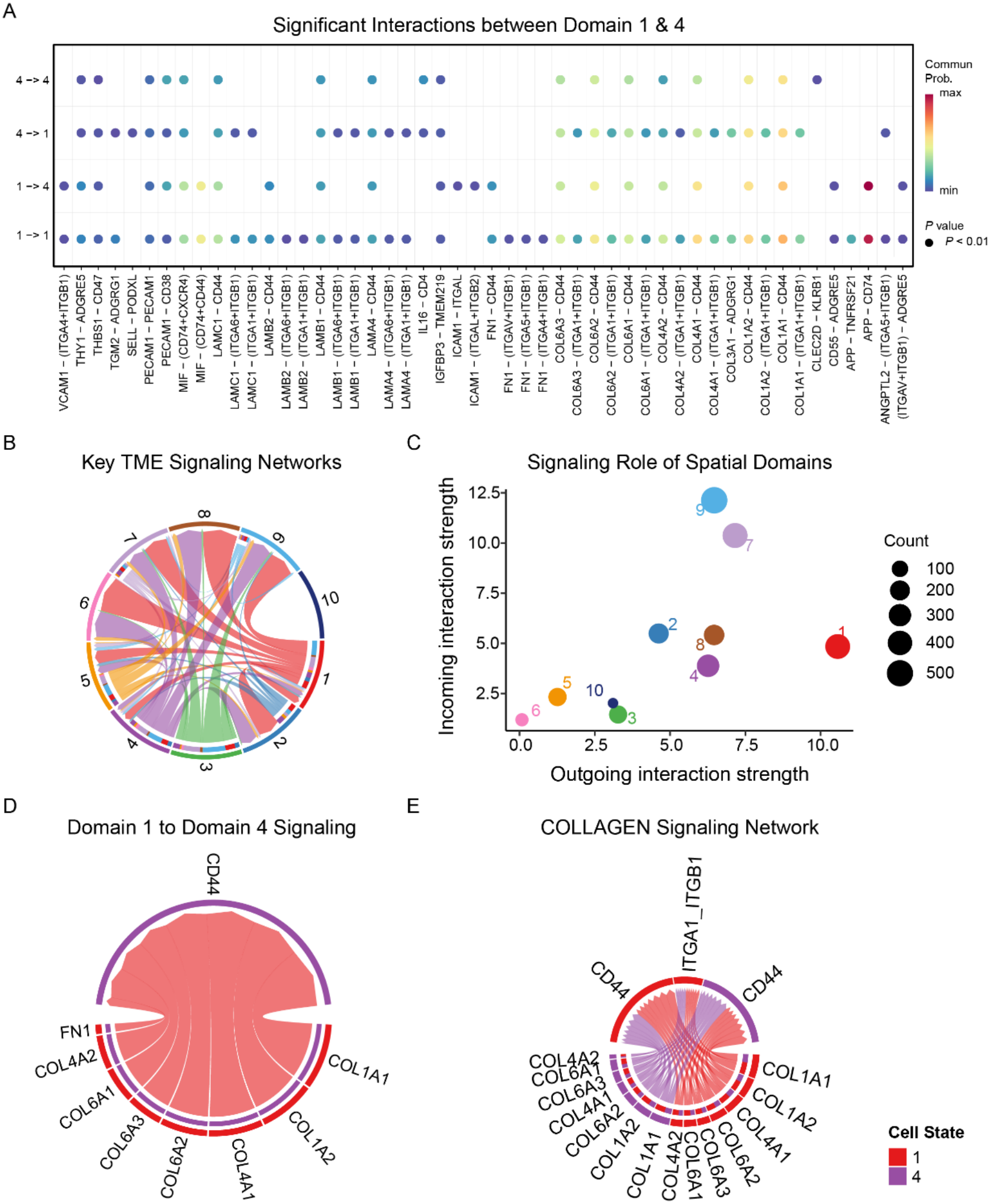
Spatial interactome and extracellular matrix-mediated crosstalk within the tumor microenvironment. **(A)** Bubble plot detailing significant ligand-receptor interactions bidirectionally between Domain 1 and Domain 4. All displayed interactions satisfy *P <* 0.01, and the color gradient represents communication probability. **(B)** Chord diagram illustrating the global signaling networks across all ten identified spatial domains. **(C)** Scatter plot of network centrality displaying the outgoing and incoming interaction strengths for each spatial domain. **(D)** Chord diagram detailing the specific extracellular matrix (ECM)-receptor signaling axis from Domain 1 to Domain 4. **(E)** Detailed chord diagram of the COLLAGEN signaling network between Domain 1 and Domain 4.

We next mapped the global communication network across all ten spatial domains to place these local interactions within the broader TME landscape (Fig. 7B). Network centrality analysis identified Domain 1 as the predominant signaling source within the entire spatial ecosystem, exhibiting the highest outgoing interaction strength (Fig. 7C).

Focusing on the specific mechanistic links at the tumor boundary, chord diagram visualizations illustrated that Domain 1 orchestrates robust expression of collagen-family genes (including *COL1A1, COL1A2, COL4A1, COL4A2*, and *COL6A1-3*) and fibronectin (*FN1*) (Fig. 7D, E). These matrix ligands emitted from Domain 1 specifically converged on *CD44* expressed by the adjacent immune cells in Domain 4. Concurrently, the COLLAGEN signaling network (Fig. 7E) revealed that Domain 1 predominantly utilizes the ITGA1-ITGB1 integrin complex within its own compartment for autocrine stromal remodeling.

Taken together, these signaling patterns reveal a coherent model in which the invasive tumor-stroma margin actively modulates the adjacent immune-infiltrated bed via a directed collagen/fibronectin-CD44 axis while reinforcing its own desmoplastic expansion through autocrine integrin signaling (*48*). More broadly, this application demonstrates how GRACE’s sharp, continuity-preserving domain delineation prevents cross-compartment signal dilution, empowering downstream interactome analyses to uncover directional boundary crosstalk.

## Discussion

In this study, we developed GRACE, a deep learning framework designed to capture the intrinsic dual continuity of biological tissues by uniting spatial expression gradient graphs with sequential continual learning. Across seven diverse datasets spanning sequencing-based, targeted image-based, and near-cellular resolution platforms, GRACE consistently achieved superior or highly competitive domain identification accuracy, strong cross-platform robustness, and biologically interpretable characterization of complex 3D tissue microenvironments.

A primary mechanistic advantage of GRACE lies in its topology-aware 3D Spatial Neighbor Network (3D SNN) coupled with joint contrastive and topological optimization. Most single-slice graph neural networks construct spatial graphs solely from isotropic 2D Euclidean proximity, which treats neighboring spots symmetrically regardless of transcriptional direction and can blur or over-fragment continuous biological transitions. By projecting 2D physical coordinates onto a transcriptome-aware 1D continuous gradient and fusing them into a 3D SNN, GRACE explicitly encodes directional expression anisotropy while preserving horizontal physical constraints. Consistent with this design, our ablation analyses confirmed that the spatial gradient representation, topological reconstruction, and contrastive alignment act synergistically, with each component proving indispensable for sharp structural delineation.

When extending spatial domain identification to serial tissue sections, existing multi-slice pipelines face distinct bottlenecks: alignment-dependent workflows are susceptible to coordinate misalignment under tissue deformation or non-overlapping geometries, whereas alignment-free joint-embedding approaches typically pool consecutive sections as unordered batches and must navigate a delicate trade-off between batch-effect removal and over-correction. GRACE offers an alternative paradigm by modeling serial sections as ordered observations through sequential continual learning. Through universal feature alignment and a decoupled memory architecture, re-initializing the local Spatial Expression Gradient Network per slice while sequentially inheriting global GAT-AE weights with decayed fine-tuning, GRACE transfers structural knowledge across tissue depths without requiring rigid physical registration. Retroactive evaluations on the DLPFC cohorts confirmed that this strategy not only prevents severe catastrophic forgetting across historical slices, but frequently induces positive backward transfer, improving mean multi-slice ARI over independent training and outperforming single-slice baselines.

Crucially, explicitly preserving spatial continuity translates directly into finer biological interpretability within heterogeneous tumor microenvironments. In human breast cancer, GRACE subdivided a morphologically uniform invasive ductal carcinoma region (IDC_2) into two physically adjacent yet functionally divergent compartments: a *COL1A1*/*POSTN*-high, stromal-remodeling cancer-associated fibroblast (CAF) niche enriched in focal adhesion and ECM-receptor signaling, and an *MGST1*/*ABCA12*-high metabolically resistant subpopulation enriched in cytochrome P450 xenobiotic metabolism and ABC transporters. Similarly, at near-cellular 16 µm resolution in Visium HD colorectal cancer, GRACE delineated an invasive, desmoplastic tumor-stroma margin (Domain 1) cleanly segregated from an adjacent B-cell/plasma-cell immune hub (Domain 4), uncovering a directional collagen/fibronectin–CD44 signaling axis modulating the immune niche alongside autocrine ITGA1–ITGB1 stromal remodeling. These findings demonstrate that modeling continuous spatial transitions enables the recovery of subtle functional niches that discrete, isotropic partitioning may overlook.

Several limitations warrant future investigation. First, GRACE currently relies on transcriptomic profiles and spatial coordinates without incorporating matched histological imaging features (e.g., H&E morphology), which could supply complementary phenotypic priors to refine ambiguous histological boundaries. Second, scaling GRACE to ultra-large whole-slide datasets with hundreds of thousands of spatial bins will benefit from subgraph sampling or sparse attention strategies to reduce GPU memory overhead. Finally, as spatial multi-omics technologies advance, extending GRACE’s sequential continual learning framework to jointly integrate spatial epigenomic and proteomic modalities, and to handle discontinuous cross-condition or cross-donor cohorts, will further broaden its utility for reconstructing functional 3D tissue atlases.

## Materials and Methods

### Datasets and Data Preprocessing

We evaluated GRACE on diverse spatial transcriptomics (ST) datasets spanning sequencing-based (10x Visium, Stereo-seq), image-based/targeted (BaristaSeq, osmFISH, MERFISH, STARmap), and high-resolution (Visium HD) platforms. Detailed dataset specifications, including tissue types, spot/bin counts, and gene coverage, are summarized in Table S2.

During preprocessing, spots or bins outside the primary tissue region were excluded. Highly variable genes (HVGs) were selected from raw count matrices using *Scanpy* (*49*), followed by library-size normalization and log-transformation. Feature selection was tailored to each platform: for the DLPFC dataset, the top 3,000 HVGs were retained to capture subtle transcriptional transitions across cortical layers and ensure broad reference gene coverage for cross-slice alignment in continual learning; for other genome-wide sequencing datasets (human breast cancer, mouse embryo, and human colorectal cancer), the top 2,000 HVGs were selected to balance signal retention, sparsity-related noise suppression, and computational efficiency; for targeted image-based panels (mouse primary visual cortex BaristaSeq, 79 genes; mouse somatosensory cortex osmFISH, 33 genes; mouse hypothalamus MERFISH, 155 genes; mouse primary visual cortex STARmap, 1,020 genes), all genes passing basic quality control were retained without HVG filtering.

For the three-slice BaristaSeq mouse primary visual cortex dataset, cells outside the six annotated cortical layers were excluded, retaining 1,525, 2,042, and 1,690 cells across Slices 1 to 3, followed by library-size normalization (target_sum = 100) and log1p transformation in *Scanpy*.

For near-cellular resolution analysis, the Visium HD human colorectal cancer dataset (16 × 16 µm bin size, Square_016um; 131,228 bins in total) was cropped to a region of interest (X: 57,000–62,000; Y: 16,000–21,000; 6,909 raw bins) covering normal colonic glands, the tumor invasive margin, and adjacent stroma. Bins with fewer than 100 total UMIs and genes expressed in fewer than 10 bins were filtered out.

### Spatial Expression Gradient Graph Construction

GRACE constructs a transcriptome-aware 3D Spatial Neighbor Network (3D SNN) in two sequential steps (Fig. 1A).

#### Learning spatial expression gradients

First, a Spatial Expression Gradient Network projects 2D physical coordinates onto a 1D latent gradient scalar that captures continuous variation in gene expression across the tissue. Let **S** ∈ ℝ^*N*×2^ denote the z-score standardized 2D spatial coordinate matrix for *N* spatial spots/bins, and **X**_HVG_ ∈ ℝ^*N*×*G*^ denote the log-normalized expression matrix for *G* selected HVGs. An encoder *f*_enc_: ℝ^*N*×2^ → ℝ^*N*×1^ maps **S** to the per-spot gradient representation **Z**_grad_:

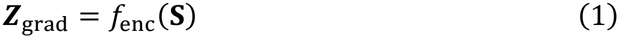

During optimization, an auxiliary decoder *f*_dec_: ℝ^*N*×1^ → ℝ^*N*×*G*^ reconstructs the HVG expression profile 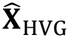 solely from **Z**_grad_:

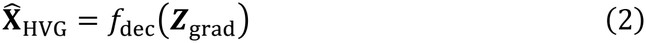

where *f*_enc_ and *f*_dec_ are parameterized as multi-layer perceptrons with ReLU activations in their hidden layers. The network is trained independently by minimizing the Mean Squared Error (MSE) reconstruction loss:

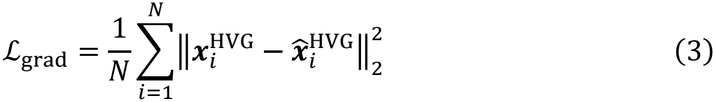

where 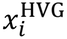, 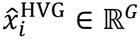 denote the observed and reconstructed expression vectors of spot *i*, respectively. The network is optimized using the Adam optimizer with a learning rate of 0.01 for up to 2,000 epochs, incorporating an early stopping mechanism with a patience of 50 epochs to prevent overfitting. Once trained, the learned gradient representation **Z**_grad_ is retained and fixed for graph construction.

#### Constructing the 3D SNN

Next, **Z**_grad_ is z-score standardized across all spots and rescaled by the maximum standard deviation of the 2D physical coordinates (*x, y*), yielding a 3D coordinate representation *c*_*i*_ = (*x*_*i*_, *y*_*i*_, *z*_*i*,scaled_) ∈ ℝ^3^ for each spot *i*. A K-Nearest Neighbors (KNN) search (default *k* = *6*) is performed in this 3D space to identify the neighborhood set *N*_*i*_ of each spot *i*. Continuous spatial edge weights 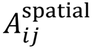 are then assigned using an adaptive Gaussian kernel:

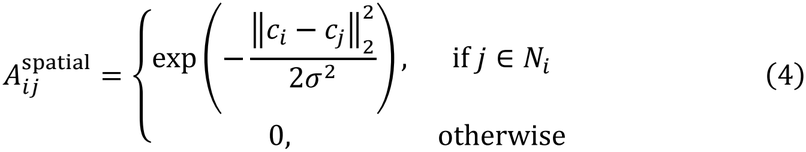

where the bandwidth *σ* is dynamically set to the median Euclidean distance to the nearest neighbors. Self-loops are added to the resulting symmetric spatial adjacency matrix. *A*^spatial^ is further fused with an expression similarity matrix **S**^exp^ ∈ ℝ^*N*×*N*^ computed via a Gaussian kernel over the normalized HVG profiles *x*_*i*_, *x*_*j*_ ∈ ℝ^*G*^ to enforce transcriptomic consistency:

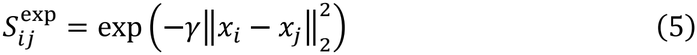

where *γ* > 0 denotes the kernel scale parameter controlling similarity decay. The final fused adjacency matrix *A* ∈ ℝ^*N*×*N*^ is obtained via element-wise (Hadamard) multiplication:

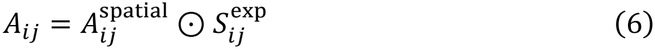

### Graph Attention Autoencoder and Feature Augmentation

We employ a Graph Attention Autoencoder to extract topology-aware representations. For the encoder, the input consists of the HVG expression matrix **X** and the constructed SNN adjacency matrix **A**. The encoder utilizes stacked Graph Attention Layers with hidden dimensions of 512 and 128, projecting spot features into a 30-dimensional latent space. At layer *l* ∈ {0, …, *L* − 1}, let 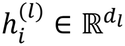 denote the input feature vector of spot *i* (with 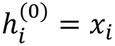 and *d*_0_ = *G*). The attention coefficient 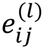 between spot *i* and neighbor *j* ∈ *N*_*i*_ is computed as:

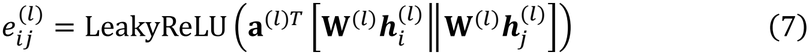

where 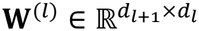 is a learnable linear transformation matrix, 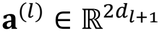 is a learnable attention vector, and ⋅ ‖ ⋅ denotes vector concatenation. The coefficients are normalized across *N*_*i*_ using the softmax function:

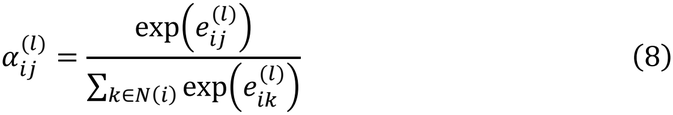

The node embeddings are updated and passed through an Exponential Linear Unit (ELU) activation function:

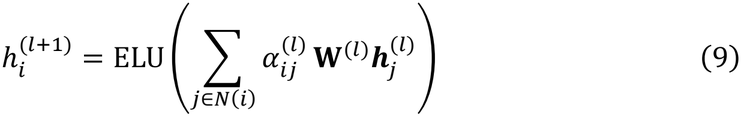

We utilize two feature augmentation strategies to generate a corrupted view 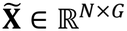: a “mild” mode applying gene-level local perturbations, consisting of random masking (15% probability), random swapping (10% probability), and random Gaussian noise injection (50% spot probability, affecting 10% of genes with *σ* =0.1), and an “aggressive” mode utilizing random permutation across the spot dimension. Both the original view **X** and the augmented view 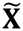 are fed into the shared GAT encoder to produce dual latent embeddings **H**_1_, **H**_2_ ∈ ℝ^*N*×*d*^ (where *d* = 30 is the latent embedding dimension).

### Joint Optimization and Contrastive Learning

The aggregated latent embedding **H** (the mean of **H**_1_ and **H**_2_) is passed through a dual-head decoder. Mirroring the encoder, the expression decoder applies symmetrical GAT layers (Eqs. 7–9) to generate decoded representations 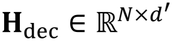, followed by a linear transformation to reconstruct the expression profile 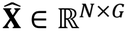:

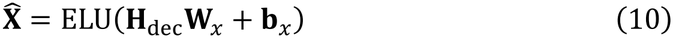

where 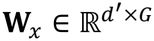 and **b**_*x*_ ∈ ℝ^*G*^ are learnable decoder parameters (*d*^′^ = 512 denotes the output dimension of the final GAT decoder layer). Simultaneously, for the topological decoder, **H** is projected into a specialized latent space 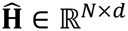 via a linear layer with ReLU activation:

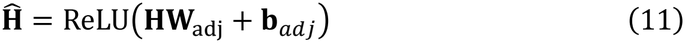

where 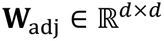 and **b**_adj_ ∈ ℝ^*d*^ are learnable parameters. The fused adjacency matrix 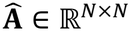 is reconstructed using the inner product of 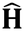 followed by a Sigmoid activation:

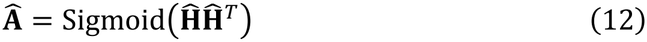

We apply a contrastive learning loss *L*_*con*_ across the dual views (**H**_1_ and **H**_2_) to enhance the discriminative power of the embeddings. Let **u**_*i*_, **v**_*i*_ ∈ ℝ^*d*^(*i* ∈ {1, …, *N*}) denote the *i* -th spot’s representations from the two views, respectively, and let 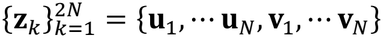. For any positive pair (**z**_*i*_, **z**_*j*_), the pairwise contrastive objective is defined as:

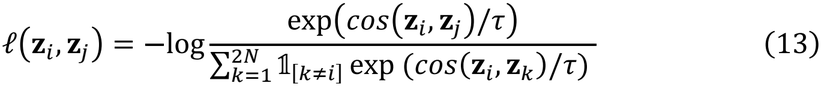

where **cos**(·,·) denotes cosine similarity, *τ* =0.5 is the temperature parameter, and 1_[·]_ is the indicator function. The overall contrastive loss pulls inter-view positive pairs together while separating intra-view and inter-view negative pairs across all *N* spots:

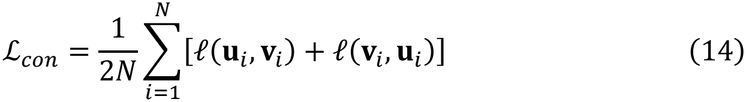

The entire GAT-AE framework is trained end-to-end in the second stage by optimizing a joint multi-loss function:

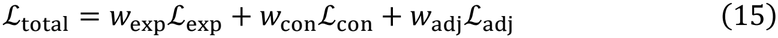

where 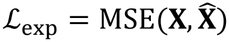and 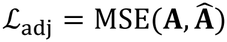are the mean squared errors for expression and topological reconstruction, respectively, and *w*_exp_, *w*_con_, *w*_adj_ are tunable hyperparameters balancing the respective penalties. The GAT-AE model is optimized using the Adam optimizer with a base learning rate of 1 × 10^−4^, a weight decay of 1 × 10^−5^, and 500 epochs for single-slice training.

### Sequential Continual Learning for Serial-Slice Modeling

GRACE incorporates a sequential continual learning (CL) strategy to process consecutive tissue slices while retaining previously acquired structural knowledge. This module is assessed under two distinct configurations: independent training (NOCL) and continual learning (CL). The sequential modeling is driven by three core mechanisms:

First, we implement a universal feature alignment strategy based on a dynamically selected anchor. Specifically, before initiating the CL process, the two terminal slices at either end of a serial sequence are first evaluated independently in single-slice mode. The terminal slice achieving the higher unsupervised Silhouette Coefficient is automatically selected as the reference anchor slice, which dictates the sequential traversal direction. The top HVGs from this reference slice are extracted to construct a universal feature set. For all subsequent physical slices *t* ∈ {2,3, … *T*}, the raw expression matrices **X**^(*t*)^ are strictly reindexed to match this universal feature set. Genes present in the reference but absent in slice *t* are zero-padded, ensuring that the input dimension remains absolutely constant across the entire sequence without introducing artificial batch artifacts:

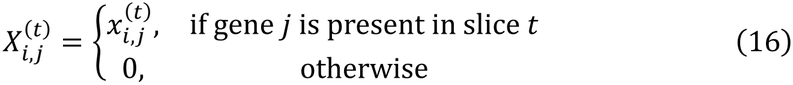

Second, we adopt a decoupled memory architecture with selective weight inheritance. Because 2D spatial coordinates vary drastically between different tissue sections, the Spatial Expression Gradient Network is re-initialized for each slice *t*, learning a local continuous gradient representation 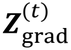 independently. Conversely, the main Graph Attention Autoencoder inherits the optimized global parameters from the preceding task to preserve topological knowledge. The GAT-AE weights are updated sequentially:

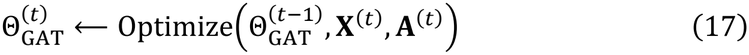

where 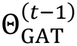 represents the weight matrix learned from the previous slice, and **A**^(*t*)^ is the slice-specific adjacency matrix constructed using 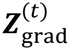 and **X**^(*t*)^.

Finally, we implement an anti-forgetting dynamic optimization strategy featuring a structured decay of training hyperparameters. For the baseline reference slice (*t* = 1), the network is trained with a standard learning rate (*η*) and a full epoch cycle (*E*). For all subsequent slices (*t* > 1), these optimization hyperparameters are halved to gently fine-tune the inherited global knowledge:

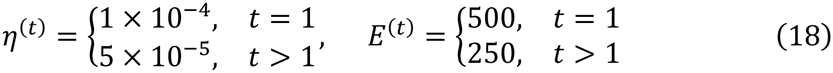

### Spatial Domain Clustering and Refinement

We perform clustering analysis on the learned latent representation **H** extracted from the optimized GRACE framework. First, principal component analysis (PCA) is applied to reduce the dimensionality of **H** to the top 20 principal components. Subsequently, the Gaussian Mixture Model (GMM)-based *mclust* algorithm is employed to identify the initial spatial clusters (*50*).

We adopt a spatial post-processing strategy consistent with established baseline methods to further enhance spatial cohesiveness and mitigate isolated clustering noise. Specifically, for each spot, a local spatial neighborhood is defined by its nearest spatial neighbors ranked by 2D Euclidean distance (default *k* = 50) (Table S3). Each spot’s cluster assignment is then updated via majority voting based on the most frequent cluster label within its spatial neighborhood.

### Downstream Analysis

#### Visualization and trajectory inference

The learned latent embeddings were projected into 2D space using UMAP for visualization (*51*), and spatial trajectories across domains were reconstructed using PAGA (*52*).

#### Differential expression and enrichment analysis

Domain-specific DEGs were identified using the Wilcoxon rank-sum test comparing each target domain against all other domains. Genes with |log_2_FC| ≥ 1 and a B&H adjusted FDR < 0.05 were considered statistically significant. GO and KEGG pathway enrichment analyses were conducted on these DEGs using the *clusterProfiler* package (*53*) via a hypergeometric test. The significance level was set at an adjusted *P* -value < 0.05, with the B&H method adopted for multiple testing correction.

#### Spatial cell–cell communication

Spatial CCC analysis was performed using *CellChat* (*54*) to infer local ligand-receptor interactions across spatial domains. Briefly, interacting pairs were systematically evaluated based on the co-expression profiles of corresponding ligands and receptors annotated in the CellChatDB database, constrained by the physical proximity of the identified spatial domains. This approach calculated the interaction probabilities and network centrality metrics, yielding statistically significant communication networks across the tumor microenvironment.

#### Gene-set signature scoring

To functionally validate the intratumoral subpopulations identified in the human breast cancer dataset (Domains 12 and 16; Fig. S10), we computed per-spot module scores for three programs: cancer-associated fibroblasts (CAF), epithelial–mesenchymal transition (EMT), and epithelial identity. Scores were calculated on log-normalized expression profiles using Scanpy’s `sc.tl.score_genes` with default control-gene background subtraction, retaining only genes present in the dataset. Reference gene sets were obtained from published resources and curated databases as follows: the CAF signature used the ecm-myCAF gene set (40 genes) from Kieffer et al. (*41*); the EMT signature used the MSigDB Hallmark 2020 Epithelial Mesenchymal Transition gene set (200 genes) (*55*); and the epithelial signature was constructed as the deduplicated union of human breast epithelial marker sets from CellMarker_2024 (Epithelial Cell Breast Human, Luminal Epithelial Cell Breast Human, Luminal Progenitor Cell Breast Human, and Myoepithelial Cell Breast Human, excluding non-human entries) (*56*). Module scores between Domain 12 and Domain 16 were compared using two-sided Mann–Whitney *U* tests.

### Baseline Methods

We systematically evaluated GRACE against ten state-of-the-art spatial transcriptomics analysis methods spanning single-slice domain identification and multi-slice integration/alignment (Table S4). For single-slice benchmarking, we included graph neural network-based approaches such as STAGATE (*7*) and SEDR (*10*); contrastive learning frameworks like GraphST (*9*), stDCL (*11*), and stGRL (*12*); and DeepST (*8*), which integrates histological images with gene expression data. For serial-section and multi-slice comparisons, we additionally benchmarked alignment-free integration methods including BANKSY (*25*), STAligner (*27*), and spCLUE (*22*), as well as the spatial alignment-assisted GraphST-PASTE pipeline combining GraphST with PASTE (*18*). For all competing methods, we used the default hyperparameters recommended in their original publications. Detailed information regarding these comparative methods is provided in Table S4.

### Evaluation Metrics

We evaluated spatial clustering and sequential modeling using external metrics (with ground-truth annotations), unsupervised internal metrics, and a continual learning metric.

#### External Evaluation Metrics

We utilized the ARI as the primary evaluation metric, supplemented by NMI, AMI, and Homogeneity to assess distinct clustering behaviors.

The Rand Index (RI) calculates the probability that the clustering result and true annotation agree in their label assignments for a randomly chosen pair of samples. By adjusting the expected value of the RI to ensure consistency, the ARI is derived as follows:

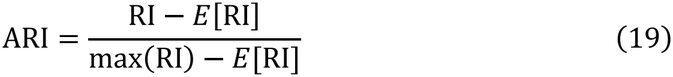

Let **Y** represent the ground truth actual clusters and **C** represent the predicted clusters. NMI and AMI quantify the similarity between the two assignments based on mutual information *I*(**Y**; **C**) and entropy *H*(*·*):

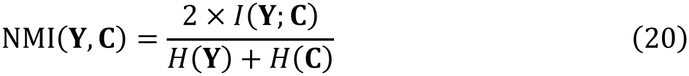

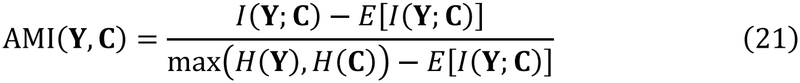

Homogeneity (*H*) assesses whether each predicted cluster contains only members of a single true class, and is defined using conditional entropy:

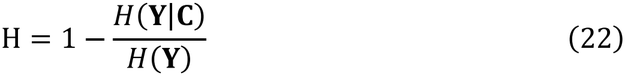

#### Internal Evaluation Metrics

When ground truth annotations are unavailable, we evaluate cluster separation and compactness using the SC, the CHI, and the DBI.

The SC value ranges from −1 to 1, where a higher value indicates that a sample is well-matched to its own cluster and poorly matched to neighboring clusters:

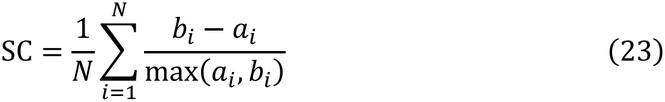

where *a*_*i*_ denotes the average Euclidean distance from sample *i* to all other spots within the same cluster, and *b*_*i*_ denotes the minimum average distance from sample *i* to the nearest outer cluster.

The CHI evaluates the ratio of between-cluster dispersion to within-cluster dispersion:

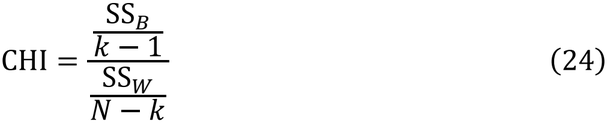

where SS_*B*_ is the overall between-cluster variance, SS_*W*_ is the overall within-cluster variance, *k* is the number of clusters, and *N* is the total number of samples. Higher CHI values denote better clustering quality.

The DBI calculates the average of the maximum ratio of within-cluster distances to between-cluster distances. Lower DBI values indicate superior clustering:

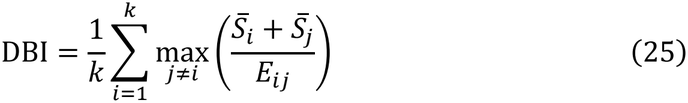

where *k* is the total number of clusters, 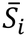 denotes the average distance from the samples in the *i*-th cluster to their centroid, and *E*_*ij*_ represents the Euclidean distance between the centroids of the *i*-th and *j*-th clusters.

#### Catastrophic Forgetting Evaluation Metric

A retroactive evaluation was performed after training the full sequence of *T* slices to quantify structural memory retention. The catastrophic forgetting metric is defined by the absolute difference between the ARI obtained immediately after the initial training of historical slice *t* (Fresh ARI) and the ARI evaluated retroactively using the final global model weights at the end of the sequential process (Retained ARI):

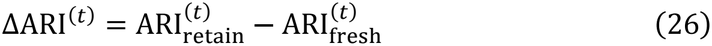

Values of *ΔARI*^(*t*)^ ≥ 0 indicate Positive Backward Transfer (structural memory gain), whereas minor negative values indicate acceptable model stability without severe catastrophic forgetting.

### Implementation Details

GRACE was implemented in Python using the PyTorch deep learning framework. All computational experiments, including GRACE and all competing benchmark methods, were executed on a Linux server equipped with a single NVIDIA GeForce RTX 4090 GPU.

### Statistical Analysis

All statistical analyses and visualizations were performed using Python and R. One-tailed Student’s *t*-test was used to compare the domain identification accuracy of GRACE against each baseline across slices and independent random initializations. The resulting *P*-values were corrected for multiple comparisons using the B&H method. Adjusted *P*-values strictly below 0.05 were considered statistically significant. In all quantitative plots, significance levels are denoted conventionally (*\** for *P <* 0.05, *\*\** for *P <* 0.01, *\*\*\** for *P <* 0.001, and *\*\*\*\** for *P <* 0.0001). Two-sided Mann–Whitney *U* tests were used for gene-set signature score comparisons.

## Author contributions

Conceptualization: Y.Liu., Q.J., M.Z., Y.P.

Methodology: M.Z., Y.Liu., H.W., Y.P., J.D., W.S., Y.Lin., W.Y.

Investigation: M.Z., H.W. Visualization: M.Z., K.X., Q.D.

Supervision: Y.Liu., W.Y., Q.J. Writing-original draft: M.Z., H.W.

Writing-review & editing: M.Z., H.W., Y.P., Q.D., J.D., K.X., Y.Lin., Q.J., W.S., W.Y., Y.Liu.

## Data, code, and materials availability

All data analyzed in this paper are available in raw form from their original authors. Specifically, the DLPFC dataset is accessible within the spatialLIBD package (https://research.libd.org/spatialLIBD/). The Mouse primary visual cortex BaristaSeq data is accessible on https://github.com/bm2-lab/iSTBench/tree/main/Data/BaristaSeq. The human breast cancer 10x Visium data is accessible on https://www.10xgenomics.com/datasets/human-breast-cancer-block-a-section-1-1-standard-1-1-0. The mouse somatosensory cortex osmFISH data is accessible on http://linnarssonlab.org/osmFISH/availability/. The mouse hypothalamus MERFISH data is accessible on https://datadryad.org/stash/dataset/doi:10.5061/dryad.8t8s248. The mouse visual cortex STARmap data is accessible on https://figshare.com/articles/dataset/STARmap_datasets/22565209?file=40038688.

The mouse embryo Stereo-seq data is accessible on https://db.cngb.org/stomics/mosta/. The human colorectal cancer Visium HD data is accessible on https://www.10xgenomics.com/datasets/visium-hd-cytassist-gene-expression-libraries-of-human-crc-v4. **S**ource code for GRACE is available at https://github.com/ysLiuAI-lab/GRACE. This study did not generate new materials.

## Supplementary Materials

The file includes: Figs. S1 to S11, Tables S1 to S4.

