## Supplementary Materials for "GRACE: Spatial Domain Identification in Serial Sections via Spatial Expression Gradient Graph and Continual Learning"


Meiyi Zhang *et al.*

Corresponding authors. Email: ysliu@hrbmu.edu.cn, wenyiyang@hit.edu.cn


**This PDF file includes:**

Figs. S1 to S11

Tables S1 to S4

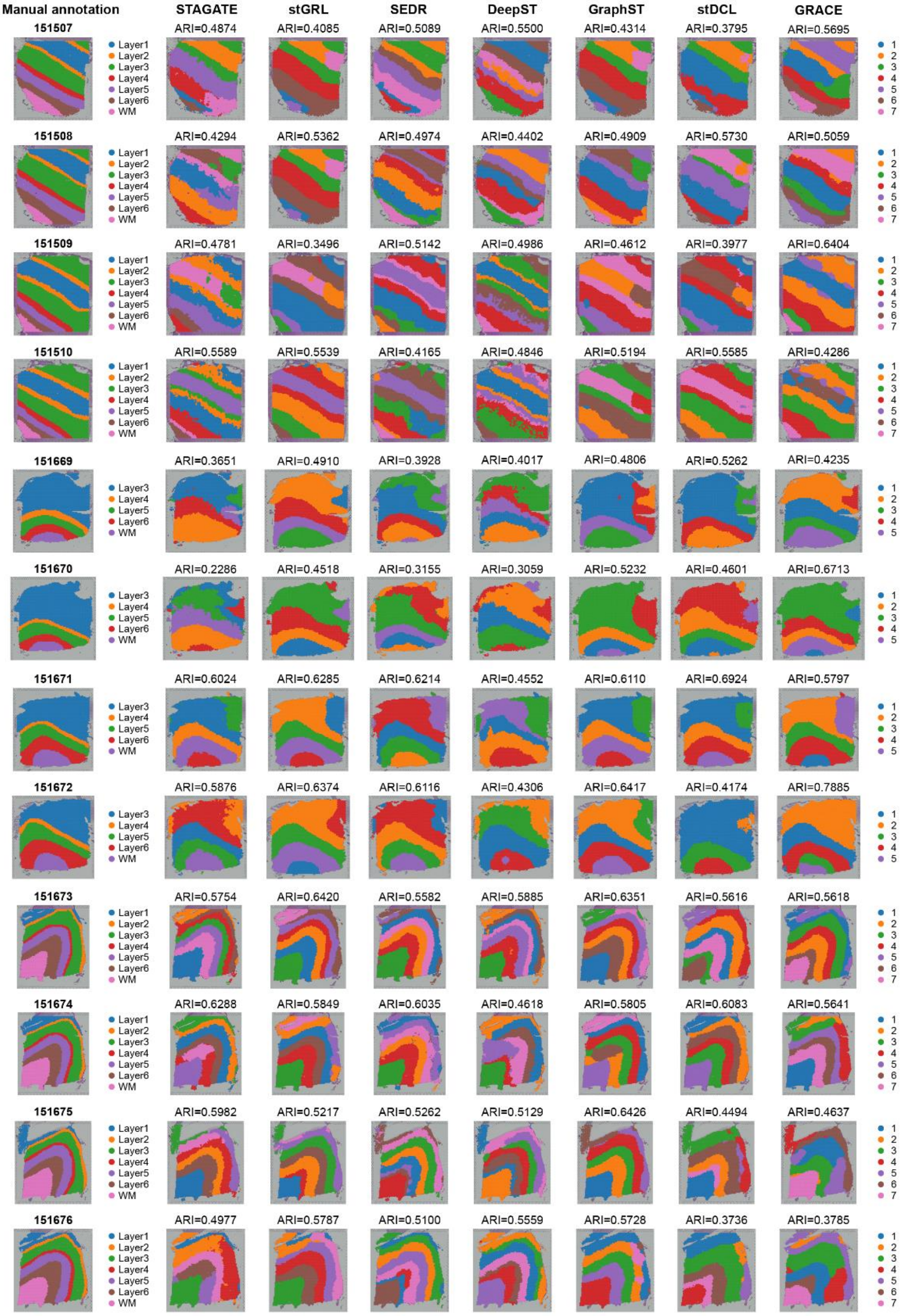


**Fig. S1.** Visualization results of spatial domain recognition of GRACE and other six methods on all 12 slices of the DLPFC dataset.

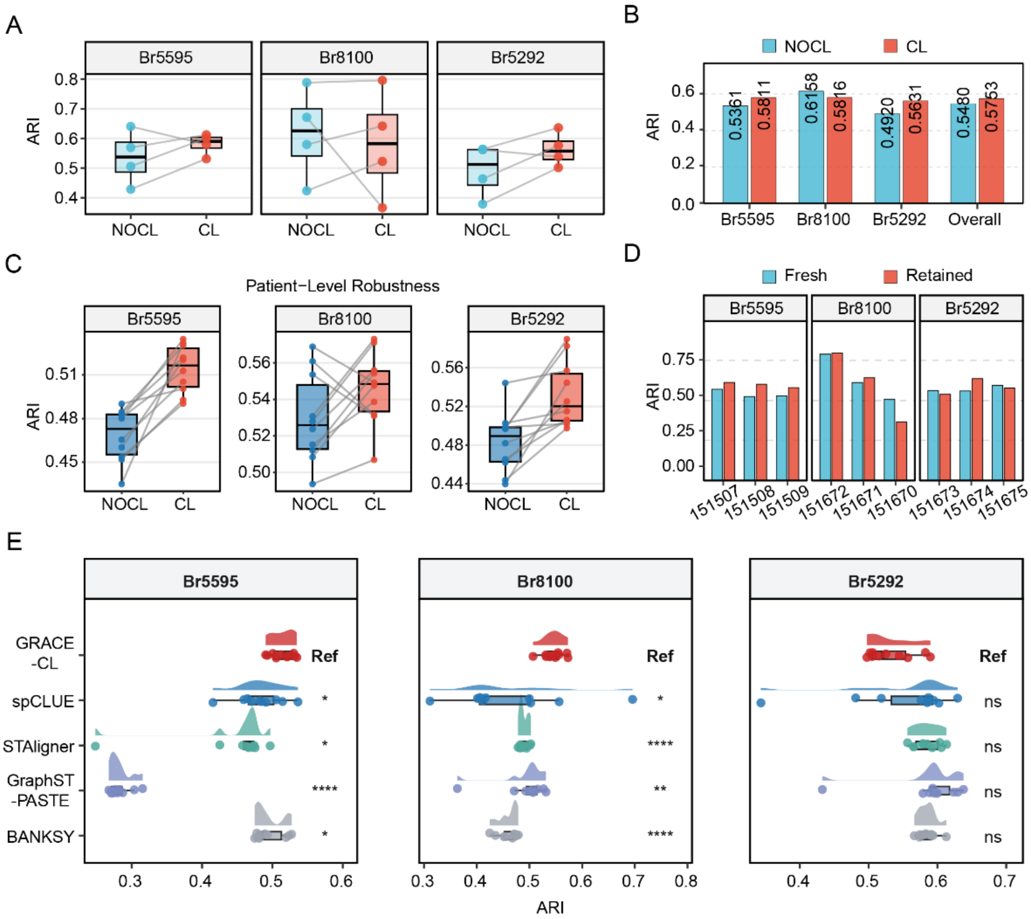


**Fig. S2. Quantitative evaluation of sequential modeling, memory retention, and donor-level multi-slice benchmarking on the DLPFC dataset. (A–B)** Paired boxplots (A) and bar plots (B) detailing the overall ARI distributions for NOCL versus CL paradigms grouped by donor. **(C)** Paired boxplots illustrating donor-level clustering robustness for NOCL versus CL across 10 independent random initializations. **(D)** Bar plots comparing the “Fresh ARI” and the “Retained ARI” for historical slices, assessing memory retention capacity. **(E)** Donor-stratified raincloud plots comparing GRACE_CL against four multi-slice integration baselines across 10 independent random runs (one-tailed Student’s *t*-test, B&H adjusted, $*: P < 0.05$, $**: P < 0.01$, $***: P < 0.001$, $****: P < 0.0001$, ns:not significant).

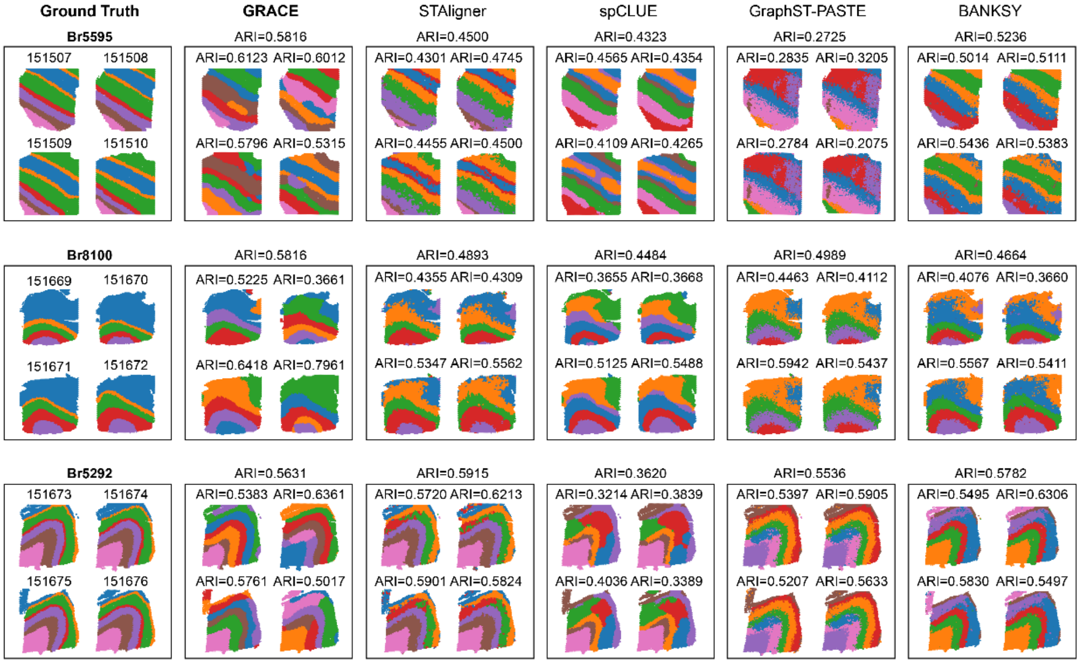


**Fig. S3. Qualitative comparison of spatial domain identification across all 12 DLPFC slices for GRACE and four multi-slice integration baselines.** Spatial domain visualizations and slice-wise/donor-average ARI scores are shown for comparing manual ground-truth annotations against GRACE, STAligner, spCLUE, GraphST-PASTE, and BANKSY. Cluster colors are assigned independently within each method.

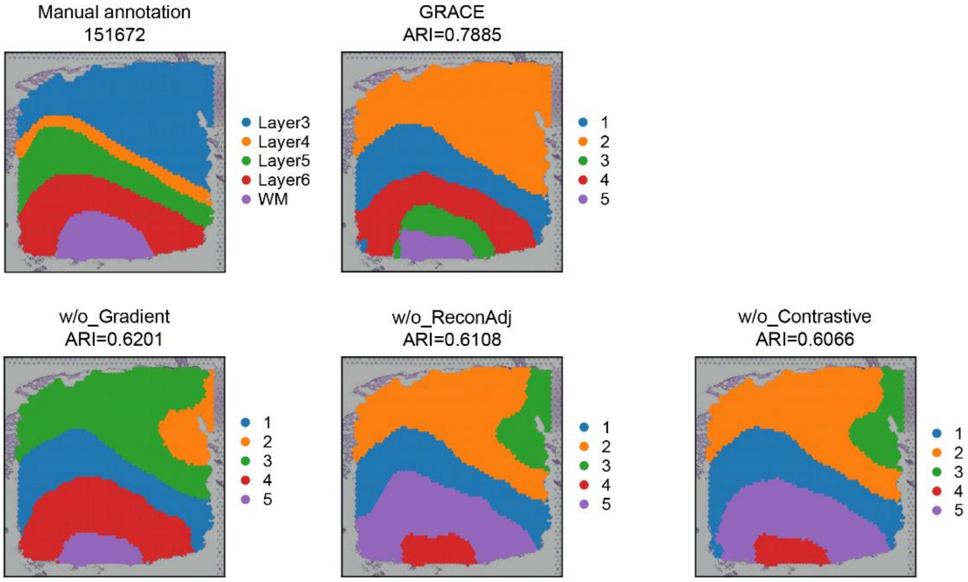


**Fig. S4. Ablation study of GRACE on DLPFC slice 151672.** Spatial domain visualizations and ARI scores comparing manual annotations against the full GRACE framework and three ablated variants: removing the 1D Spatial Expression Gradient module (w/o_Gradient), removing the topological adjacency reconstruction decoder (w/o_ReconAdj), and removing the contrastive learning module (w/o_Contrastive).

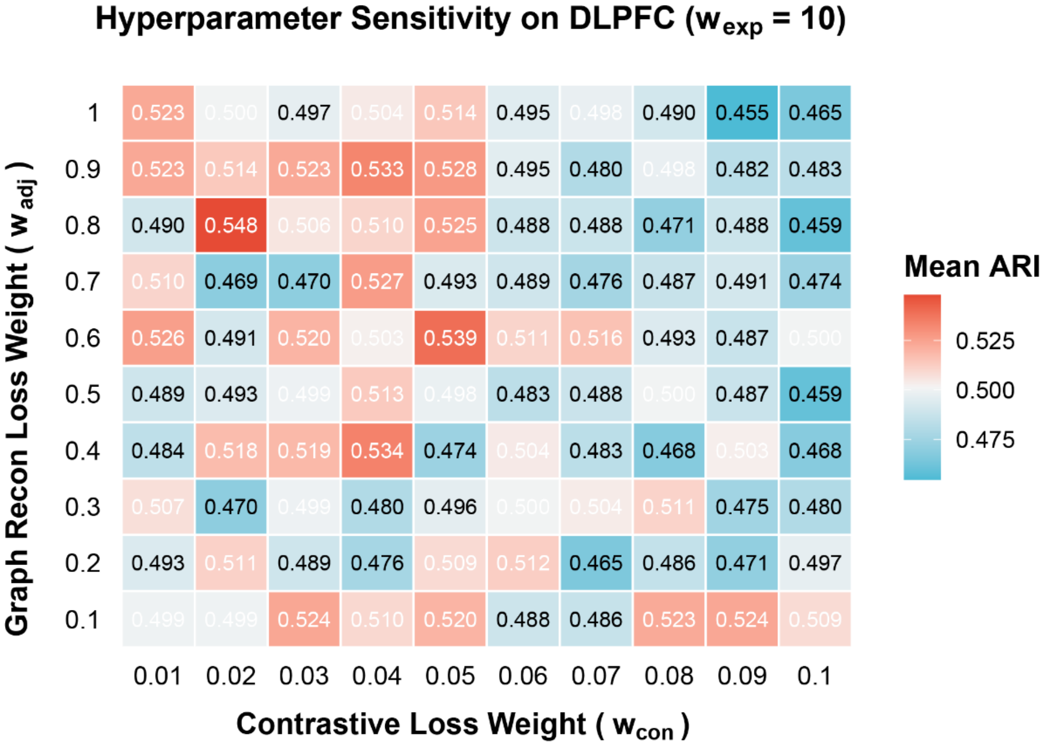


**Fig. S5. Hyperparameter sensitivity analysis of multi-loss weights on the DLPFC dataset.** The values in the heatmap represent the average ARI values of all 12 DLPFC slices.

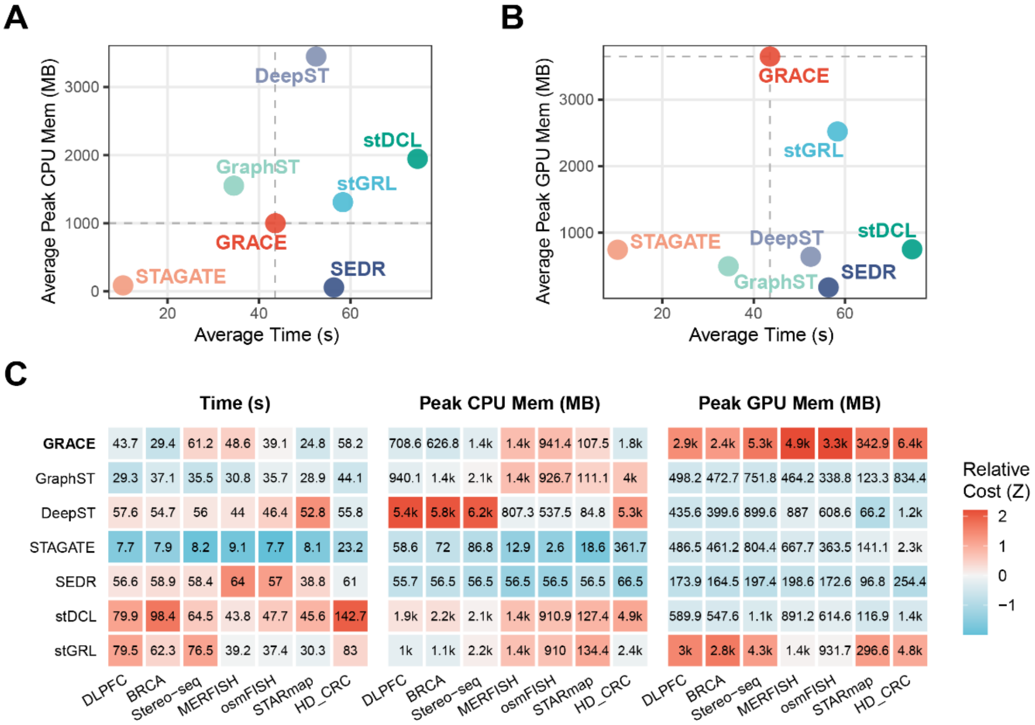


**Fig. S6. Computational efficiency and resource profiling across seven spatial transcriptomics datasets.** **(A)** Trade-off between average peak CPU memory (MB) and average runtime (s). **(B)** Trade-off between average peak GPU memory (MB) and average runtime (s). **(C)** Detailed heatmaps comparing runtime (s), peak CPU memory (MB), and peak GPU memory (MB) across seven datasets, colored by z-score normalized relative cost within each dataset.

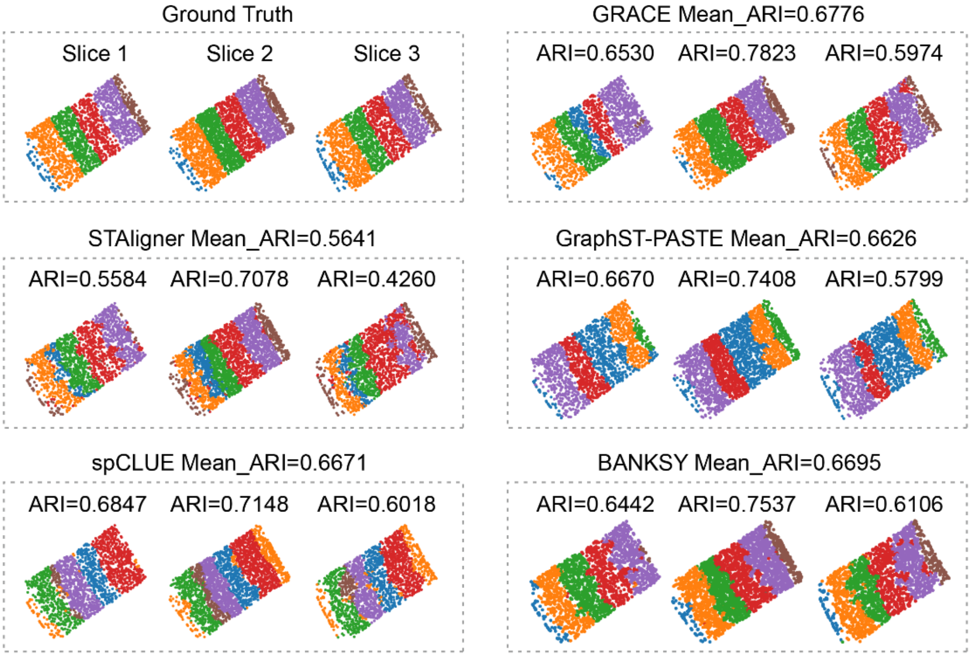


**Fig. S7. Qualitative comparison of spatial domain identification on the BaristaSeq dataset.** Ground-truth annotations (top left) and spatial clustering results produced by GRACE and four multi-slice integration baselines. Cluster colors are assigned independently within each method.

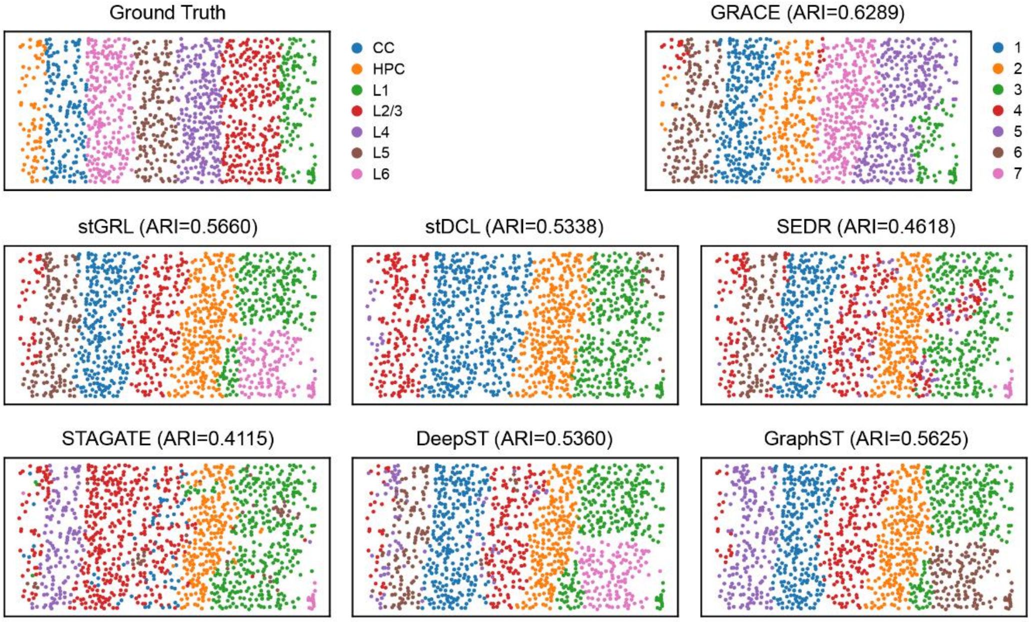


**Fig. S8.** Spatial domain identification results produced by GRACE and baseline methods on the STARmap mouse primary visual cortex (V1) dataset compared to manual annotations.

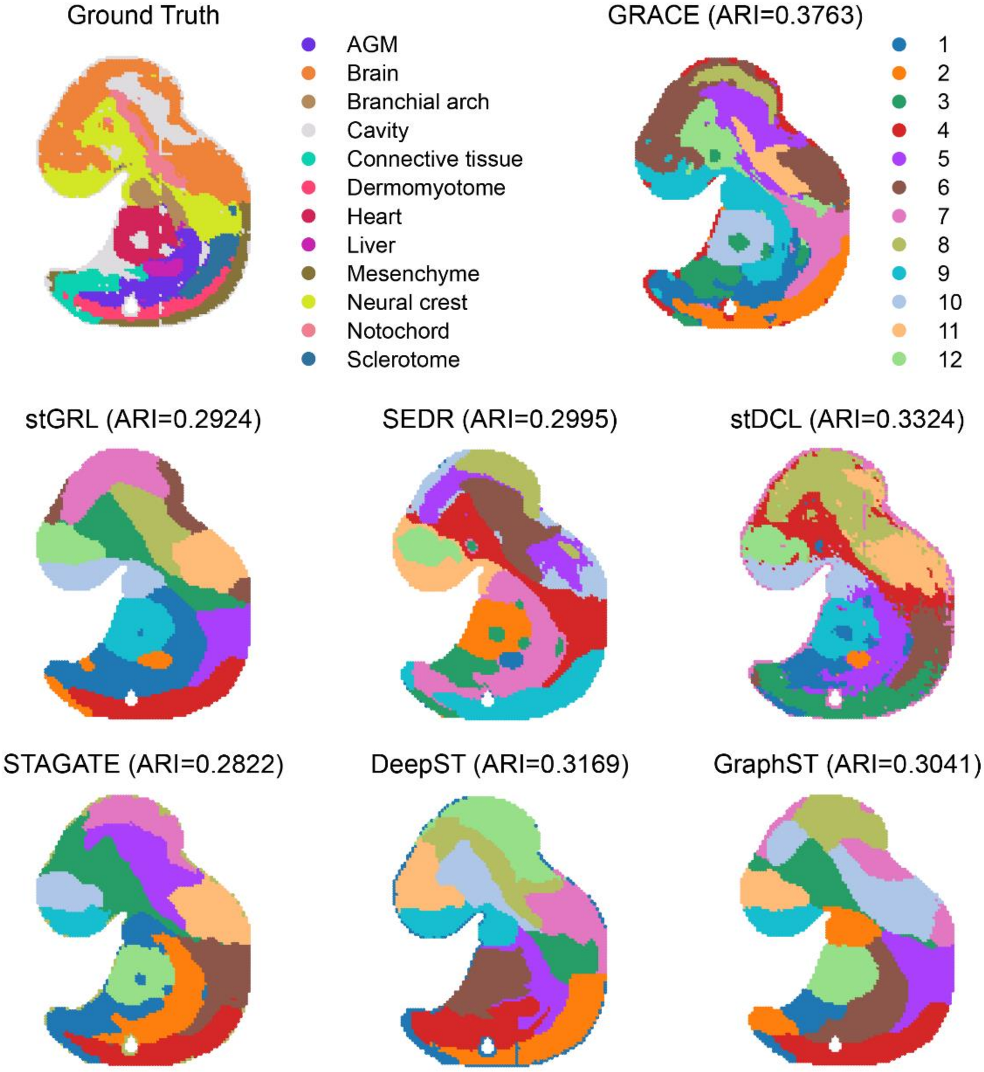


**Fig. S9.** Spatial domain identification results produced by GRACE and baseline methods on the Stereo-seq mouse embryo dataset compared to manual annotations.

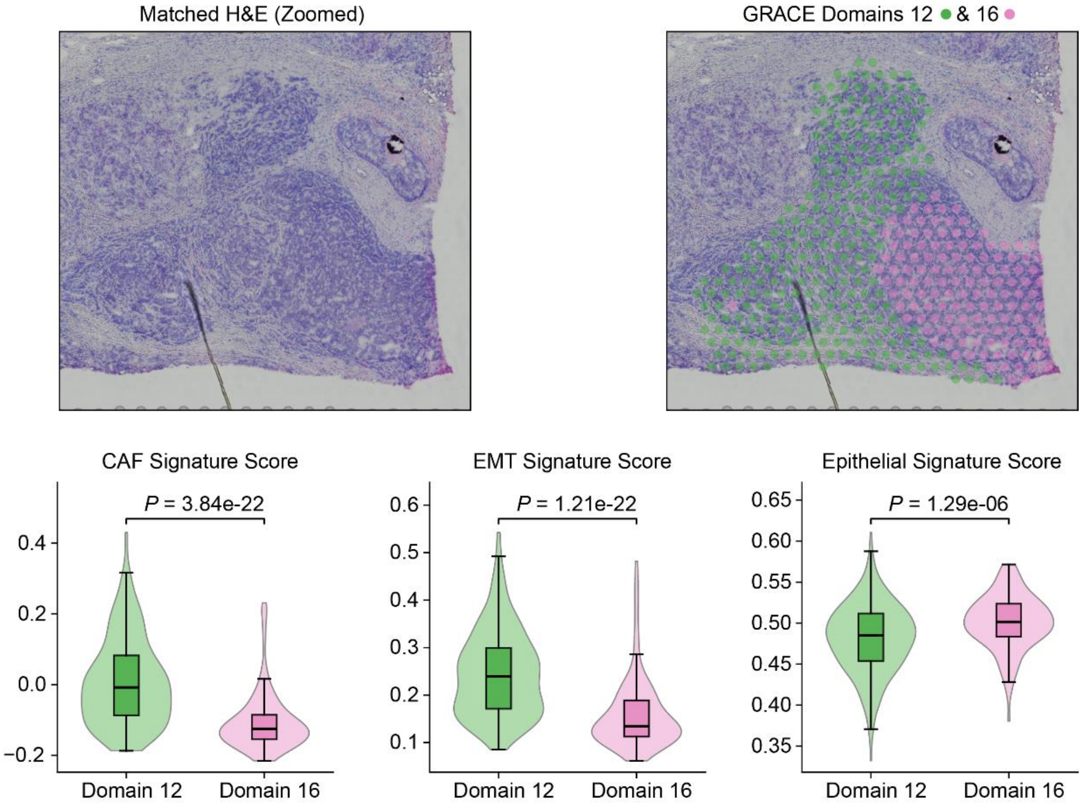


**Fig. S10. Histological and transcriptional characterization of GRACE-identified Domains 12 and 16 in the human breast cancer dataset. (Top)** Magnified view of the matched H&E tissue section (left) and spatial overlay of GRACE-identified Domain 12 and Domain 16 (right). **(Bottom)** Violin and embedded boxplots comparing gene-set module scores for cancer-associated fibroblasts (CAF; left), epithelial–mesenchymal transition (EMT; middle), and epithelial identity (right) between Domain 12 and Domain 16. Boxplots indicate the median and interquartile range (IQR), and $P$ values were calculated using two-sided Mann–Whitney $U$ tests.

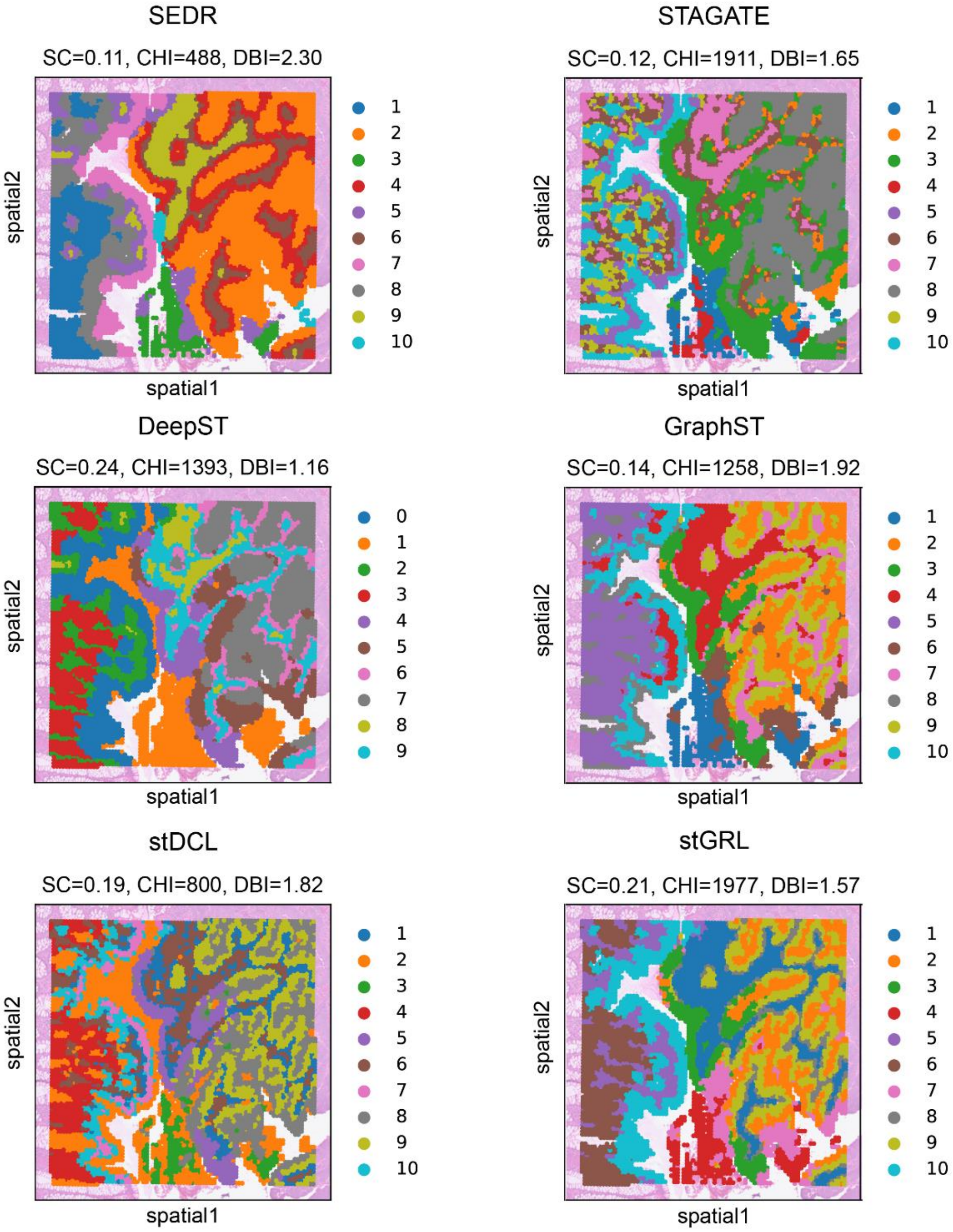


**Fig. S11.** Spatial domain identification results produced by six baseline methods on the Visium HD Human Colorectal Cancer dataset.

**Table S1. The ARI values of the DLPFC dataset in each benchmark method.**

| Dataset | STAGATE | stGRL | stDCL | SEDR | DeepST | GraphST | GRACE |
| --- | --- | --- | --- | --- | --- | --- | --- |
| 151507 | 0.4874 | 0.4085 | 0.3795 | 0.5089 | 0.5500 | 0.4314 | 0.5695 |
| 151508 | 0.4294 | 0.5362 | 0.5730 | 0.4974 | 0.4402 | 0.4909 | 0.5059 |
| 151509 | 0.4781 | 0.3496 | 0.3977 | 0.5142 | 0.4986 | 0.4612 | 0.6404 |
| 151510 | 0.5589 | 0.5539 | 0.5585 | 0.4165 | 0.4846 | 0.5194 | 0.4286 |
| 151669 | 0.3651 | 0.4910 | 0.5262 | 0.3928 | 0.4017 | 0.4806 | 0.4235 |
| 151670 | 0.2286 | 0.4518 | 0.4601 | 0.3155 | 0.3059 | 0.5232 | 0.6713 |
| 151671 | 0.6024 | 0.6285 | 0.6924 | 0.6214 | 0.4552 | 0.6110 | 0.5797 |
| 151672 | 0.5876 | 0.6374 | 0.4174 | 0.6116 | 0.4306 | 0.6417 | 0.7885 |
| 151673 | 0.5754 | 0.6420 | 0.5616 | 0.5582 | 0.5885 | 0.6351 | 0.5618 |
| 151674 | 0.6288 | 0.5849 | 0.6083 | 0.6035 | 0.4618 | 0.5805 | 0.5641 |
| 151675 | 0.5982 | 0.5217 | 0.4494 | 0.5262 | 0.5129 | 0.6426 | 0.4637 |
| 151676 | 0.4977 | 0.5787 | 0.3736 | 0.5100 | 0.5559 | 0.5728 | 0.3785 |
| **MEAN** | **0.5031** | **0.5320** | **0.4998** | **0.5064** | **0.4738** | **0.5492** | **0.5480** |

**Table S2. Description of all ST datasets used in this study.**

| Platform | Tissue | Section | Spots | Genes | URLs |
| --- | --- | --- | --- | --- | --- |
| 10x Visium | DLPFC | 151507 | 4,226 | 33,538 | https://research.libd.org/spatialLIBD |
| | | 151508 | 4,384 | | |
| | | 151509 | 4,789 | | |
| | | 151510 | 4,634 | | |
| | | 151669 | 3,661 | | |
| | | 151670 | 3,498 | | |
| | | 151671 | 4,110 | | |
| | | 151672 | 4,015 | | |
| | | 151673 | 3,639 | | |
| | | 151674 | 3,673 | | |
| | | 151675 | 3,592 | | |
| | | 151676 | 3,460 | | |
| | Human Breast Cancer | None | 3,798 | 36,601 | https://www.10xgenomics.com/datasets/human-breast-cancer-block-a-section-1-1-standard-1-1-0 |
| BaristaSeq | Mouse primary visual cortex | Slice 1 | 1,525 | 79 | https://github.com/bm2-lab/iSTBench/tree/main/Data/BaristaSeq |
| | | Slice 2 | 2,042 | | |
| | | Slice 3 | 1,690 | | |
| osmFISH | Mouse somatosensory cortex | None | 4,839 | 33 | http://linnarssonlab.org/osmFISH/availability |

| | | | | | |
|---|---|---|---|---|---|
| MERFISH | Mouse hypothalamus | 0.14 | 5,926 | 155 | https://datadryad.org/stash/dataset/doi:10.5061/dryad.8t8s248 |
| STARmap | Mouse primary visual cortex | None | 1,207 | 1,020 | https://figshare.com/articles/dataset/STARmap_datasets/22565209?file=40038688 |
| Stereo-seq | Mouse embryo | E9.5_E1_S1 | 5,913 | 25,568 | https://db.cngb.org/stomics/mosta |
| Visium HD | Human Colorectal Cancer | Square_016um | 131,228 | 18,132 | https://www.10xgenomics.com/datasets/visium-hd-cytassist-gene-expression-libraries-of-human-crc-v4 |

**Table S3. $k$ values used for ST data with varying resolutions.**

| Data | $k$ |
| --- | --- |
| 10x Visium | 50 |
| BaristaSeq | 50 |
| MERFISH | 50 |
| STARmap | 50 |
| osmFISH | 50 |
| Stereo-seq | 1 |
| Visium HD (bin size: 16 μm) | 1 |

**Table S4. Description of all benchmarking methods.**

| Method | Category[1] | Platform | Year | Github |
| --- | --- | --- | --- | --- |
| DeepST | S | Python | 2022 | https://github.com/JiangBioLab/DeepST |
| STAGATE | S | Python | 2022 | https://github.com/zhanglabtools/STAGATE |
| GraphST | S | Python | 2023 | https://github.com/JinmiaoChenLab/GraphST |
| SEDR | S | Python | 2024 | https://github.com/JinmiaoChenLab/SEDR |
| stDCL | S | Python | 2025 | https://github.com/Philyzh8/stDCL |
| stGRL | S | Python | 2025 | https://github.com/luxin-heart/stGRL |
| PASTE[2] | M | Python | 2022 | https://github.com/raphael-group/paste |
| STAligner | M | Python | 2023 | https://github.com/zhanglabtools/STAligner/ |
| BANKSY | M | R | 2024 | https://github.com/prabhakarlab/Banksy |
| spCLUE | M | Python | 2025 | https://github.com/EnchantedJoy/spCLUE |

*Note:*

1. Categories: S – single-slice, M – multi-slice.
2. In multi-slice benchmarking, PASTE is combined with GraphST for spatial alignment as the GraphST-PASTE pipeline.
